# Modulation of low repeat timing-dependent LTP at CA1 pyramidal cell synapses by endogenously released catecholamines along the longitudinal axis of the mouse hippocampus

**DOI:** 10.64898/2026.12.08.772284

**Authors:** Babak Khodaie, Thomas Munsch, Elke Edelmann, Volkmar Leßmann

## Abstract

Dopamine shapes reward and punishment induced learning in the mammalian brain and regulates LTP at Schaffer collateral-CA1 synapses of the hippocampus that is involved in these learning processes. Spike timing-dependent plasticity (STDP) paradigms at SC-CA1 synapses are due to their short duration and action potential firing patterns considered as physiological stimulus for the induction of timing-dependent LTP (t-LTP) that might mimic memory relevant synaptic plasticity processes *in vivo*. Here, we investigated whether six repeats of STDP stimulation within 10 s at SC-CA1 synapses can be gated by retroactive, endogenous dopamine release to develop t-LTP. Our results show that this form of low repeat t-LTP is crucially regulated by endogenous dopamine release from catecholaminergic fibers in the CA1 region throughout the dorso-ventral hippocampal axis. Using optogenetic silencing of dopamine release from these fibers, we show that the presence of endogenously released dopamine only until the end of STDP stimulation is insufficient to allow expression of t-LTP. Rather, the presence of endogenously released dopamine until at least 5-15 min after delivering the STDP stimulus is mandatory to allow expression of t-LTP at SC-CA1 synapses. Overall, these results support the idea that reward- or punishment-related dopamine signaling can retroactively associate a specific experience (encoded by t-LTP) with a temporally distant rewarding or punishing outcome (encoded by dopamine release).

## INTRODUCTION

Interconnected synaptic circuits of hippocampus (HIP), entorhinal cortex (EC) and the medial prefrontal cortex (mPFC) crucially contribute to learning and episodic memory formation in mammals^1^. The hippocampus encodes spatial coordinates of the environment by enhanced firing of selected place cells. This is an important feature of the hippocampal circuitry that underlies navigation processes in rodents. However, the way these place codes are translated and integrated into behavioral responses is not well understood. A key point to this translation is the differential organization of the hippocampus along its septo-temporal (longitudinal) axis. Whereas the capacity of hippocampal place cells to encode accurate place information declines from the dorsal to the ventral pole, hippocampal connectivity to prefrontal and subcortical sites that relates such place information to behavioral processes shows an opposite gradient ^2^. Therefore, the dorsal hippocampus (DH) has been assigned to be especially important for navigation and performance in spatial memory tasks, while ventral and intermediate hippocampus (VH, IH) contribute more strongly to emotional learning processes ^3–5^. This role of IH and VH is reflected by their strong afferent connections to the mPFC and subcortical areas (e.g. amygdala) involved in emotional processes, whereas such afferents are sparse for DH, which instead has strong afferent connections to visuospatial areas (e.g. retrosplenial cortex and caudomedial EC). The IH shows appreciable precision of place cells combined with relatively high density of afferent connections to the mPFC. This might explain why the IH has recently been assigned to specifically encode fast remapping of place cells towards higher-value goal locations and translation of rapid (one-trial) place learning into navigational performance ^2,6^ ^7–9^.

Spatial and emotional mnemonic functions are both regulated by catecholaminergic modulation through dopamine and noradrenaline ^1,10,11^ released by axonal fibers that project from the ventral tegmental area (VTA) or the locus coeruleus (LC) to the hippocampus (reviewed e.g. in ^12^). Activity-dependent long-term potentiation (LTP) of glutamatergic synaptic transmission in hippocampus and interconnected brain areas is considered to generate action potential firing patterns and sequences in these neuronal networks that represent memory engrams (reviewed e.g. in ^13–16^). LTP at Schaffer collateral (SC) synapses to hippocampal CA1 pyramidal cells (PCs) is a widely investigated type of synaptic plasticity in the entorhinal cortex-hippocampus-medial prefrontal cortex (EC-HIP-PFC) memory circuitry. Therefore, plasticity mechanisms identified at SC-CA1 synapses are considered to be prototypic for synaptic plasticity effects that correlate with formation of memory traces in the brain (see e.g. ^17^).

While the groundbreaking studies of canonical LTP in the 1970ies (e.g. ^18^) typically used long-lasting tetanic stimulation over several minutes, spike-timing-dependent plasticity (STDP) requires less frequent repetition, fulfills the Hebbian learning rule ^19^, and relies on precisely timed pairing of few pre- and postsynaptic action potentials. Therefore, STDP is now widely considered a biologically plausible model for synaptic modifications occurring during learning *in vivo* ^16,20–22^.

We recently established for SC-CA1 synapses a minimal STDP protocol that can elicit efficient timing-dependent LTP (t-LTP) by just 3-6 repeats of paired presynaptic and postsynaptic spike firing within 5-10 seconds ^23,24^. This rather mild and therefore physiologically relevant low repeat pairing of pre- and postsynaptic spikes resembles firing patterns that can be recorded in CA1 in freely behaving rodents during hippocampus-dependent memory formation *in vivo* (e.g. ^25^).

On the network level, the catecholamines noradrenaline and dopamine are well known to modulate learning and memory functions that are processed in the EC-HIP-mPFC circuitry ^26–29^. Likewise, catecholamines also regulate LTP and STDP at most glutamatergic synapses in the brain, stressing the strong connection between synaptic plasticity and learning mechanisms ^29–33^. Dopamine and β-adrenergic modulation of STDP has been reported e.g. in visual cortex, mPFC, striatum and hippocampus of rodents (see e.g. ^34–39^. In the same brain areas, complementary neuromodulatory effects can be observed with acetylcholine and serotonin ^34,37,40^. However, the temporal requirements governing STDP modulation vary depending on neuromodulator, brain region, and species (reviewed e.g. in ^34^).

We recently observed neuromodulatory effects of endogenous dopamine also for low repeat t-LTP at SC-CA1 synapses in intermediate hippocampus of juvenile mice ^23^. Since this low repeat STDP paradigm elicits long-lasting t-LTP upon just six repeats of paired pre- and postsynaptic spiking within 10 sec, we hypothesized that such a mild protocol might be most sensitive to neuromodulation. In the current study, we thus systematically investigated the effects of endogenous dopamine (DA) and noradrenaline (NA) on low repeat t-LTP along the longitudinal axis of the hippocampus in 4-8 weeks old mice. First, we studied the innervation density of catecholaminergic fibers in DH, IH, and VH. Secondly, we used selective antagonists to verify the effects of endogenously released DA and NA signaling on the efficacy of t-LTP induction in DH, IH and VH. Finally, using optogenetic inhibition of endogenous catecholamine release we revealed that extracellular DA is required until 3-5 min *after* STDP stimulation to gate t-LTP. This observation is consistent with a role of DA as retroactively released reinforcement signal during memory formation.

## MATERIALS AND METHODS

### Animals

All experiments were performed according to the ethical guidelines for using animals in experiments and were carried out following the European Committee Council Directive (2010/63/EU) and approved by the local animal care committee (Landesverwaltungsamt Sachsen-Anhalt).

We used 4-8 weeks old male C57/BL6J mice (Charles River, Germany; own breeding colony) for all electrophysiological experiments in WT mice. For optogenetically assisted electrophysiological experiments we used 4-8 weeks old male Ai39-TH-Cre mice. For these experiments, Ai39 reporter mice (Jackson Laboratory, ^41^) with Cre-dependent expression of the halorhodopsin eNpHR3.0-EYFP, were crossed with tyrosine hydroxylase-dependent Cre-driver mice (TH-IRES-Cre; EMMA: 00254, ^42^, kindly provided by Frank Ohl (Leibniz Institute for Neurobiology, Magdeburg, Germany). The resulting heterozygous Ai39-TH-Cre offspring, express eNpHR3.0-EYFP selectively in catecholaminergic neurons. Correct genotype of mice was determined by PCR from ear punches.

### Preparation of hippocampal slices

We did not extract the hippocampi before cutting but rather prepared brain slices from intact hemispheres and used two different cutting planes. Sagittal cuts were generated to obtain dorsal hippocampal slices (DH), whereas transversal cuts were used to obtain intermediate (IH, early slices) and ventral slices (VH, late slices, compare ^24^). Recordings were obtained from either left or right hippocampus at comparable frequency.

Briefly, animals were deeply anesthetized using forene (Isofluran CP, cp-pharma, Germany) prior to decapitation. The brain was rapidly dissected and transferred into ice-cold artificial cerebrospinal fluid (ACSF) cutting solution containing (in mM): 125 NaCl, 2.5 KCl, 26 NaHCO_3_, 0.8 NaH_2_PO_4_, 25 glucose, 6 MgCl_2_, 1 CaCl_2_, saturated with 95% O_2_ and 5% CO_2_ (pH 7.2-7.4; 303-305 mOsmol/kg).

Preparation of sagittal slices from DH: after chilling the brain in ice-cold solution, the hemispheres were separated along the midline with a sagittal cut. Each hemisphere was then mounted with the medial surface onto the stage of the vibratome (VT 1200 S, Leica, Germany), and 350 μm-thick slices were cut in the sagittal plane by sectioning from the lateral surface, parallel to the midline ^24,43^. To obtain transversal slices for IH and VH, the whole brain, with both hemispheres containing the hippocampus and entorhinal cortical parts, was sectioned transversely at 350 μm thickness, starting from the cortical surface. After slicing, a surgical cut was made in the CA2 region, perpendicular to the surface of the slices, to disconnect excessive CA3 input to CA1, thereby preventing epileptiform activity originating from CA3 projections. Slices were transferred to a custom-made interface chamber containing pre-warmed (at 32°C) cutting solution and incubated for 25 minutes. Following incubation, the chamber was kept at room temperature (∼21°C) for at least 1 hour before individual slices were placed in the recording chamber ^24,44^. Whole cell patch-clamp recordings were conducted on CA1 pyramidal neurons in submerged slices continuously superperfused with pre-warmed (30 ± 0.2°C) carbogenated (95% O_2_, 5% CO_2_) ACSF (125 mM NaCl, 2.5 mM KCl, 0.8 mM NaH_2_PO_4_, 25 mM NaHCO_3_, 25 mM Glucose, 1 mM MgCl_2_, 2 mM CaCl_2_; pH 7.4; 301-303 mOsmol/kg) at a flow rate of 1-2 ml/min.

Different receptor agonists and antagonists were bath applied in specific subsets of experiments (for details, see Results). To selectively block GABA_A_ receptor mediated inhibition, picrotoxin (100 μM; Sigma Aldrich) was added to the recording ACSF. Dopaminergic modulation of spike-timing-dependent plasticity (STDP) was examined using the D1-like receptor antagonist SCH23390 (SCH, 10 μM) and the D2-like receptor antagonist Sulpiride (Sul, 10 μM, Sigma-Aldrich, Germany). The non-selective β-adrenergic receptor antagonist propranolol (PNN,10 μM, Sigma-Aldrich, Germany) and the selective α1-adrenergic antagonist prazosin (10 μM, Tocris, Germany) were added to the recording ACSF to assess noradrenergic regulation of STDP. To demonstrate rescue of optogenetic inhibition of dopamine release, 20 µM exogenous dopamine (DA + 40 μM Ascorbic Acid as antioxidant, both Sigma-Aldrich, Germany) was added to the recording solution. Agonists and antagonists were applied at specified times, as indicated in the respective results sections.

### Electrophysiological recordings

Individual pyramidal neurons along the dorso-ventral axis of the CA1 region were visualized using differential interference contrast (DIC) infrared video microscopy (RT-SE series camera; Diagnostic instruments, Michigan, USA) for whole-cell patch-clamp recordings in acute hippocampal slices. Glass pipettes (resistance 4-6 MΩ, Science Products) were filled with an internal solution containing (in mM): 10 HEPES, 20 KCl, 115 K-gluconate, 10 Na-phosphocreatine, 0.3 Na-GTP, and 4 Mg-ATP (pH 7.4, 285-290 mOsmol/kg). A liquid junction potential of +10 mV of the pipette solution was corrected for in all recordings. Cells were held at -70 mV in current-clamp or voltage-clamp mode using an EPC-8 patch-clamp amplifier (HEKA, Lambrecht, Germany). A focal glass stimulation pipette (resistance 0.7 – 0.9 MΩ), filled with recording ACSF, was positioned in the Stratum radiatum (SR) of the CA1 subfield to evoke excitatory postsynaptic potentials (EPSP) at SC-CA1 synapses, delivered at a frequency of 0.05 Hz. Stimulus intensity was adjusted to evoke 30%–50% of maximal EPSP amplitudes (corresponding to 4–5 mV; stimulus duration 0.7 ms; intensity 90–700 μA; ^23,24^)

### Induction of spike timing-dependent plasticity

Spike timing-dependent plasticity (STDP) was induced by repeated pairing of an EPSP, evoked by focal extracellular stimulation of SC fibers, with either a single postsynaptic action potential (AP) or a burst of 4 APs (at 200 Hz) induced by somatic current injection (2 ms; 1 nA) through the recording electrode.

Spike timing intervals (Δt) were measured as the time between the onset of the evoked EPSP and the peak of the first action potential and set to +10 ms. This pairing protocol was repeated six times at 0.5 Hz to induce timing-dependent long-term potentiation (t)-LTP using either 6× 1:1 or 6× 1:4 stimulation protocols (compare ^23,24,44^). EPSPs were elicited every 20 s (0.05 Hz) for 10 minutes baseline period, and continued for 30 minutes following STDP induction. A separate group of cells, designated 0:0, was stimulated at 0.05 Hz for 40 minutes without STDP pairing to verify unchanged synaptic responses in the absence of t-LTP stimulation (negative control).

### Tyrosine-Hydroxylase immunohistochemistry

Brain slices were prepared from 4 weeks or 8-15 weeks old male C57BL6 mice. Animals were anesthetized using isoflurane and decapitated. After opening the cranium, brains were quickly removed and placed in ice-cold ACSF solution. Brains were cut to 400 μm thick acute coronal (for dorsal hippocampus) or transversal brain slices (for intermediate and ventral hippocampus) using a vibratome (Leica VT 1200 S). Slices containing the hippocampus were selected, fixed in 4% PFA for 2 h and incubated in 30% sucrose over night at 4 °C. Slices were then cryosectioned to 40 μm thick tissue samples using a microtome (CM1850; Leica Biosystems, Nussloch, Germany) and further processed for antibody staining. Tissue samples were incubated 3× 10 min with 0.3% Triton in PBS at room temperature (RT), then preincubated 1 h with 10% Donkey serum in PBS (2% BSA, 0.3% Triton, RT), followed by incubation for 48 h (at 8°C) with an anti-Tyrosine Hydroxylase (TH) primary antibody (AB152, Merck, 1:500) in PBS (10% Donkey serum, 2% BSA, 0.3% Triton, RT). After 3× washing with PBS at RT, sections were incubated for 2 h with an Alexa 555 labeled Donkey anti-rabbit secondary antibody (1:500 in PBS + 0.2% Triton). After 3x rinsing with PBS, sections were placed on object slides and sealed with Immunomount under coverslips ^45,46^.

### Image acquisition and processing

TH-antibody stained 40 µm thick sections were illuminated (filter settings: excitation: 535 ± 20 nm, DC mirror: 584 nm, emission: 584 ± 20 nm) with green light and fluorescence images were captured with a 20× magnification objective using a SPOT digital camera (8 bit) that was attached to a LEITZ DM R fluorescence microscope (Leica, Wetzlar, Germany). Excitation light intensity, exposure time (1000 ms) and all other parameters for image acquisition were identical for all sections from the three hippocampal areas (i.e. DH, IH, VH) and the different hippocampal subfields (i.e. CA1, CA3, DG). Captured images of left and right hippocampus were analyzed with ImageJ (https://imagej.nih.gov/ij/). All images were thresholded identically (Min: 25, Max: 90 of 255 a.u.) throughout all sections from all hippocampal areas and subregions. Rectangular ROIs of equal size were centered on the pyramidal cell layers in CA1 or CA3 region, including proximal apical as well as proximal basal dendritic trees. In the DG, ROIs were centered on the granule cell layer including proximal dendritic trees towards perforant path and the CA4 region. Anatomical features were assessed using the Allen Mouse Brain Atlas ^47^. ROI positioning was similar for DH, IH, and VH. The ROIs were cropped and analyzed with an ImageJ macro for integrated intensity divided by the analyzed area. The technical assistant performing the image analysis was not aware of the hypothesis underlying the experiment.

### Optogenetic modulation of dopamine release

To assess whether endogenously released dopamine (DA) from catecholaminergic fibers in our brain slices is involved in DA-dependent t-LTP, we performed optogenetic silencing of dopamine release in acute hippocampal slices. In these experiments we used Ai39-TH-Cre mice that express eNpHR3.0-EYFP selectively in catecholaminergic neurons. For control of transgene expression, acute coronal brain sections (350 µm thick) were prepared from Ai39-TH-Cre mice (N/animals = 3, n/slices = 6). Coronal sections included the ventral tegmental area (VTA), which contains a high density of dopaminergic somata and served as a positive control for EYFP expression (**Fig. 5A**). The slices were imaged with confocal microscopy (Zeiss LSM 780; excitation: 488 nm; emission: 519–621 nm; compare **Fig. 5B**). EYFP expression was also examined in the hippocampus and detected in stratum radiatum of CA1 region. Illumination of hippocampal slices in the patch clamp recording chamber with a Schott KL 1500 LCD cold light source (continuous spectrum of 380-800 nm) hyperpolarized catecholaminergic fibers projecting from VTA and LC to the hippocampus, thereby reversibly inhibiting DA release (compare **Fig. 5**).

This type of co-illumination with blue and yellow light was reported previously to allow long-lasting silencing of eNpHR3.0-EYFP expressing neurons without noteworthy inactivation of the halorhodopsin Cl^-^ pump (see e.g. ^48^). Moreover, the same halorhodopsin (eNpHR3.0) was reported to silence dopaminergic axons during long-lasting (>10 min) illumination *in vivo* ^49^. In our experiments, light stimulation was applied either continuously throughout the experiment, or initiated at defined time points during the t-LTP experiments, as described in the Results section (see **Fig. 6A**).

### Functional validation of inhibited dopamine release in Ai39-TH-Cre slices

To validate inhibition of dopamine (DA) release (compare **Fig.5**), recordings were performed in acute slices prepared from Ai39-TH-Cre animals. Ambient extracellular DA is known to depolarize the resting membrane potential (RMP) and increase the spiking frequency of CA1 pyramidal cells ^35^. Thus, we continuously recorded the RMP for approximately 10 minutes during light exposure, and for 10 minutes during post-illumination recovery to assess the time course of DA depletion and DA recovery. Action potential (AP) firing frequency was assessed in response to different steps of depolarizing current injection (1 s, 20 to 180 pA) before and after DA depletion. Finally, STDP protocols were applied to Ai39-TH-Cre mice slices, either in the presence (abbreviated as Ai39-TH-Cre_ON_) or absence (abbreviated as Ai39-TH-Cre_OFF_) of long-lasting light illumination (compare **Fig. 5**).

During STDP experiments (compare **Fig. 6**), the optogenetic silencing of catecholaminergic fibers in conjunction with the constant ACSF superfusion leads to washout of DA from the slices. The time course of this extracellular DA depletion (as determined in **Fig. 5**) was used to verify the time window of DA presence required to observe successful t-LTP (compare corresponding Results section (**Fig. 5 and 6**)). In another set of experiment, exogenous dopamine (DA; 20 μM) was added to the ASCF during STDP recording to test whether it could rescue the impaired t-LTP in Ai39-TH-Cre_ON_ slices (see **Fig. 5F**).

### Data acquisition and data analysis

Whole-cell recordings were obtained using a patch-clamp amplifier (EPC-8, HEKA, Germany) connected to a LiH8 + 8 interface (HEKA, Germany). Data were filtered at 3 kHz and digitized at 10 kHz using PATCH MASTER software (HEKA, Germany). Data analysis was performed using FITMASTER (HEKA, Germany). Current clamp mode at a holding potential of -70 mV was used in all experiments. The mean of EPSP slope was calculated from the initial 2 ms following EPSP onset. The baseline of synaptic responses before inducing STDP was set to 100% (average over 10 min), and all EPSPs after induction of STDP were normalized to this baseline. Changes in EPSP slopes, serving as an indicator for changed synaptic strength, were calculated as the normalized change in response size averaged between 20 and 30 min after t-LTP induction, divided by the mean EPSP slope measured during the 10 min baseline period, preceding STDP stimulation. Input resistance was monitored by hyperpolarizing current steps (250 ms; 20 pA), applied 100 ms prior to EPSP stimulation. Cells were included in the analysis if their initial resting membrane potential (RMP) was between -55 and -70 mV. Cells were excluded if their input resistance changed more than 30% during the experiment. Additionally, cells showing visible “run-up” or “run-down” of EPSP slopes during the baseline period were excluded. For graphical display of time courses, data were binned at 1 min intervals.

### Statistical analysis

Statistical analysis was performed using GraphPad Prism version 8.4 (GraphPad Software, USA) or OriginPro (OriginLab Corp., Northampton, MA, USA). Pooled data are shown as mean ± SEM, and experiments were pooled from at least three different animals per group. The numbers of recorded cells (n) and animals (N) are shown in the results section and in the figure legends. Normality was assessed using the Shapiro–Wilk test. Statistical comparisons between two independent groups were performed using a two-tailed unpaired Student’s t-test for normally distributed data. For comparisons involving more than two groups, one-way ANOVA followed by Tukey’s multiple-comparison test was used for normally distributed datasets. Non-normally distributed data were analyzed using the Kruskal–Wallis test followed by Dunn’s multiple-comparison test. A significance level of p < 0.05 was used, and statistical significance is indicated by an asterisk. The actual statistic procedures used for each experiment and the corresponding significance levels are mentioned in the text and the figure legends. Graphs were created using Corel Draw 2019.

## RESULTS

### Differential density of TH positive dopaminergic/noradrenergic fibers along the longitudinal axis of the mouse hippocampus

Given the distinct roles of dorsal (DH), intermediate (IH) and ventral hippocampus (VH) for memory formation and the shared regulation of their circuits by dopamine (DA) signaling, we asked whether catecholaminergic (dopaminergic/noradrenergic) innervation density differs along the longitudinal axis of the hippocampus. Moreover, we asked whether (dopaminergic and noradrenergic) innervation density changes in DH, IH, and VH between 4 and 8-15 weeks of age. Tyrosine hydroxylase (TH) immunoreactivity was quantified as integrated density of fluorescence intensity per unit area, which at the same time can indicate higher density of TH positive fibers and/or higher expression level of TH in these axons (see Methods). We focused our analysis of TH staining on the CA1 region where SC-CA1 synapses are located (**Fig. 1A**). In 4 weeks old animals, integrated staining densities were significantly higher in the CA1 region of DH (27.20 ± 1.62 a.u.) compared to IH (16.52 ± 1.41 a.u.) and VH (18.14 ± 2.44 a.u.; ANOVA F _(2, 57)_ = 9.98, P = 0.0002; post hoc Tukey-test, DH vs. IH P = 0.0005, and DH vs. VH, P = 0.0025, **Fig. 1B** (left)). In 8-15 weeks old animals, staining densities were slightly increased compared to juvenile animals leading to an even steeper gradient of catecholaminergic innervation along the longitudinal axis of the hippocampus (DH > IH =VH). Integrated staining densities were significantly higher in the CA1 region of DH (39.99 ± 3.13 a.u.) compared to IH (21.55 ± 2.02 a.u.) and VH (22.90 ± 4.28 a.u.; ANOVA F _(2, 31)_ = 9.28, P = 0.0007; post hoc Tukey-test, DH vs. IH P = 0.0005, and DH vs. VH, P = 0.0097, **Fig. 1B**, right).

**Figure 1:**
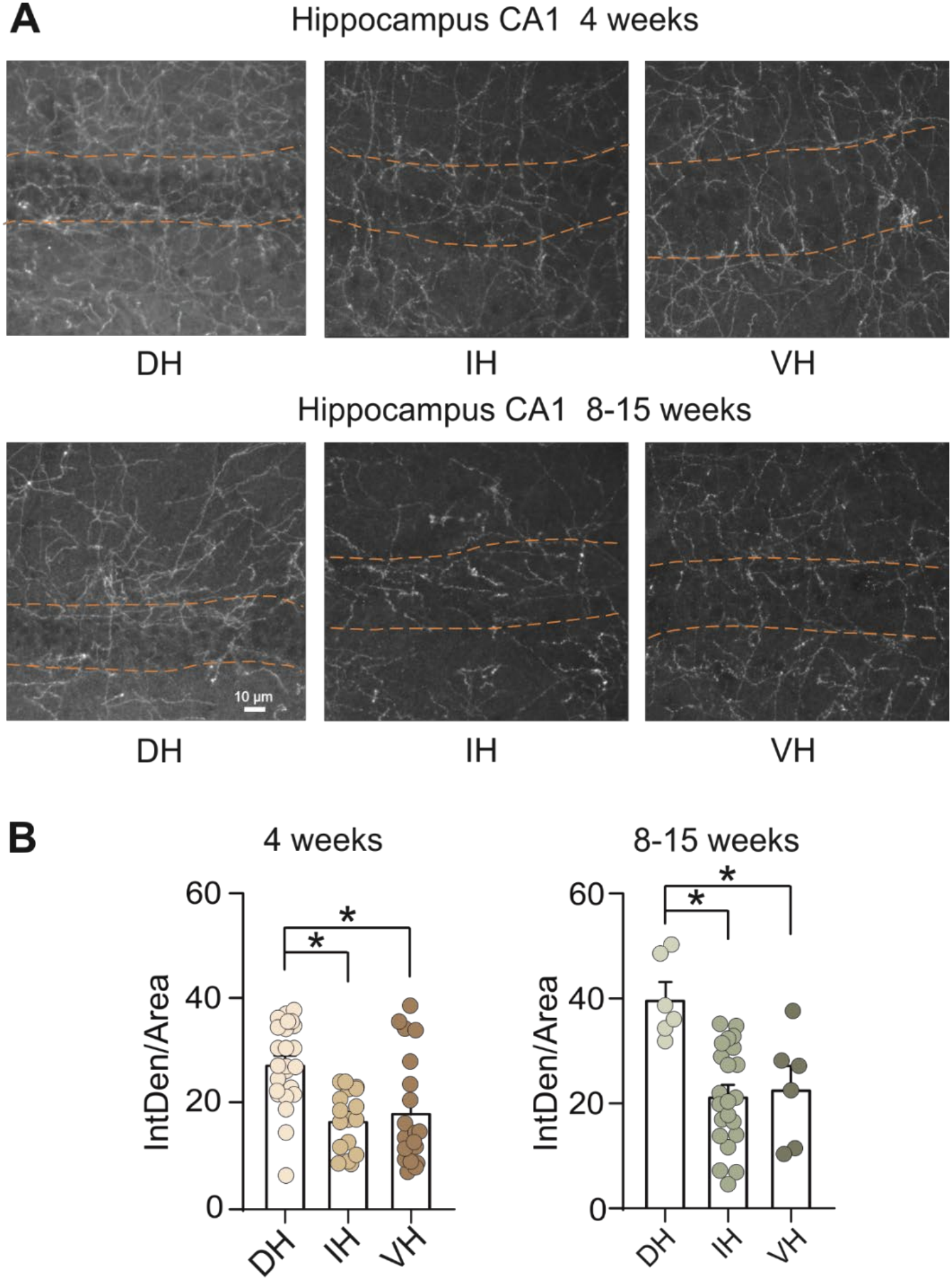
Tyrosine hydroxylase staining of catecholaminergic fibers along the longitudinal axis of the mouse hippocampus. **A)** Quantification of TH positive fibers in DH, IH, and VH in 4 weeks old and 8-15 weeks old mice. Stippled orange line indicates position of the CA1 pyramidal cell layer. TH staining intensity was determined in the pyramidal cell layer and adjacent str. oriens and str. radiatum. At both ages, 3-4 animals were investigated and TH staining was quantified in CA1 of 6-24 slices. **B)** Average **r**esults indicating significantly lower optical density of catecholaminergic fibers in IH and VH compared to DH for both age groups. Data are shown as mean ± SEM. Multiple comparisons were performed with ANOVA using post hoc Tukey’s test, * p<0.05.

A similar gradient from DH to IH/VH was observed for catecholaminergic innervation density in the CA3 region (**Fig. S1A).** However, in the dentate gyrus (DG) of the hippocampus, integrated staining densities of catecholaminergic innervation did not reveal statistically significant differences between DH, IH, and VH in either juvenile or adult animals (**Fig. S1B)**.

Overall these results demonstrate a roughly two-fold higher dopaminergic/noradrenergic innervation density in DH compared to IH/VH.

### Distinct effects of endogenously released dopamine on 6× 1:1 t-LTP along the longitudinal axis of the mouse hippocampus

Using whole-cell patch clamp recording under current clamp conditions, we wanted to determine whether dopaminergic modulation of low repeat 6× 1:1 t-LTP at SC-CA1 synapses differs between DH, IH and VH. Fast GABAergic inhibition through GABA-A receptors was blocked by the presence of picrotoxin (100 µM) in the ACSF. As reported previously (compare ^23^), this STDP paradigm consisting of just 6 repetitions (at 2 sec intervals) of one presynaptic action potential (AP) paired ∼10 ms later with one postsynaptic AP on top of the EPSP (**Fig. S2A**), induced stable t-LTP (**Fig. 2**). Of note, the magnitude of t-LTP 30 min after STDP induction significantly decreased from DH to VH (**Fig. 2A, C, and E)**. Dopamine (DA) receptor signaling is well known to modulate conventional LTP ^50^ as well as high repeat t-LTP (see e.g. ^12,35,36,51,52^). To determine the dependence of 6× 1:1 t-LTP on DA receptor signaling, hippocampal slices were incubated (starting 10 min before recording and continued until end of recording) either with the selective D1 receptor antagonist SCH23390 (10 µM), with the selective D2 receptor antagonist Sulpiride (10 µM), or with both antagonists in co-application (**Fig. 2B, D, F**).

**Figure 2:**
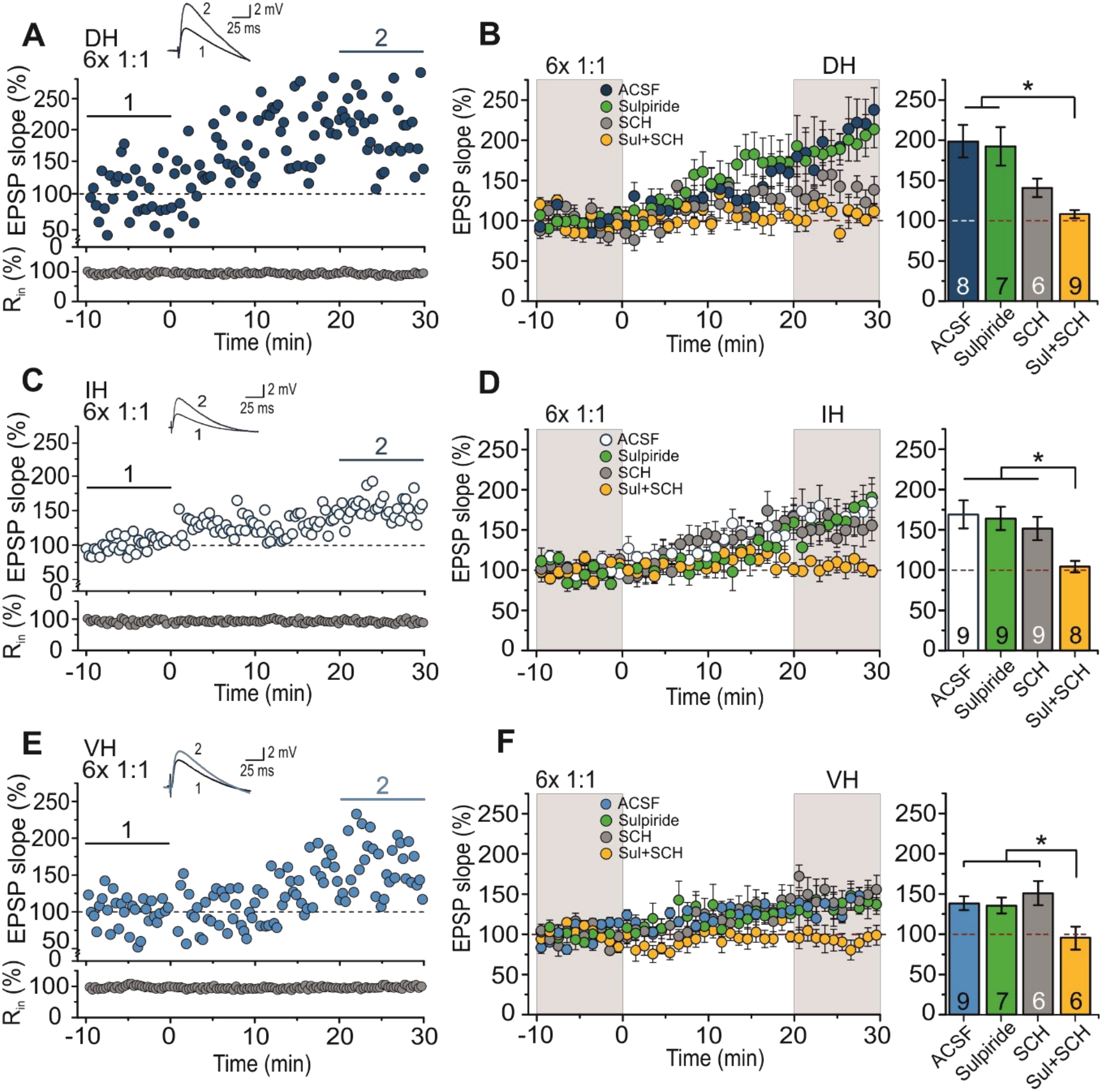
Contribution of dopamine receptor activation to regulation of low repeat 6× 1:1 t-LTP along the longitudinal axis of the hippocampus. All recordings were performed in CC mode, at -70 mV holding potential with +10 ms positive pairing of pre- and postsynaptic spikes. Typical time courses for 6× 1:1 t-LTP are shown for single pyramidal cells (PCs) in DH **(A)**, IH **(C)**, and VH **(E)**. Percent change of input resistance (grey symbols) is shown below t-LTP time courses. Low repeat 6× 1:1 protocols for t-LTP induction were tested in the presence of the D1R antagonist SCH23390 (SCH,10 μM, grey symbols), or the D2R antagonist Sulpiride (Sul, 10 μM, green symbols) compared to ACSF control (blue symbols). Co-application of D1R and D2R antagonists is shown with orange symbols. **B)** 6× 1:1 t-LTP in CA1 PCs of DH in the presence of SCH23390 (SCH; 10 µM) (n=6/N=5), or Sulpiride (Sul; 10 µM; n=7/N=4) was not significantly reduced compared to ACSF controls (n=8/N=7). However, co-application of D1R and D2R antagonists completely blocked 6× 1:1 t-LTP (n=9/N=8). **D)** Similarly, 6× 1:1 t-LTP in CA1 PCs also in IH was not significantly inhibited in the presence of SCH23390 (n=9/N=4), or Sulpiride (n=9/N=5) compared to ACSF controls (n=9/N=5), whereas co-application of both antagonists completely blocked 6× 1:1 t-LTP (n=8/N=4). **F)** Also in VH, 6× 1:1 t-LTP in CA1 PCs was not changed in the presence of SCH23390 (n=6/N=6) or Sulpiride alone (n=7/N=4), whereas co-application of both antagonists completely blocked 6× 1:1 t-LTP (n=6/N=4) compared to ACSF controls (n=10/N=8). Time course of t-LTP during 30 minutes of recording after t-LTP induction is represented on the left side. The number of recorded cells (n) is indicated in the bars. N: number of investigated animals. Data are shown as mean ± SEM. Multiple comparisons were performed with one-way ANOVA followed by Tukey’s test.* p<0.05.

Interestingly, blockade of D2 receptors alone did not significantly change the 6× 1:1 t-LTP magnitude at any of the 3 tested locations along the longitudinal axis of the hippocampus (DH: 191.58 ± 24.04%, IH: 163.62± 14.66%, and VH: 134.83 ± 10.07%, **Fig. 2B, D, F**) compared to ACSF control. Isolated D1 receptor antagonism revealed a trend towards reduced t-LTP magnitude only in DH (140.12 ± 11.83%; P=0.52) but did not significantly reduce t-LTP in IH (151.20 ± 14.92%) and VH (150.33± 15.08). In contrast, co-application of both antagonists completely blocked 6× 1:1 t-LTP compared to ACSF control in DH (Control: 197.64 ± 20.37% vs. D1+D2R blockers: 107.01 ± 5.96%; ANOVA F_(3, 26)_ = 7.307, P = 0.001; post hoc Tukey-test, P = 0.002.; **Fig. 2B**), in IH (Control: 168 ± 18.95% vs. D1 + D2R blockers: 103.94 ± 6.55%; ANOVA F_(3, 31)_ = 3.702, P = 0.022; post hoc Tukey-test, P = 0.025; **Fig. 2D**), and in VH (Control: 137.90 ± 7.84% vs. D1R + D2R blockers: 95.42 ± 12.94%; ANOVA F_(3,25)_ = 4.007; P = 0.018, post hoc Tukey -test, P = 0.045, **Fig. 2F**). This suggests a complex co-regulation of 6× 1:1 t-LTP at all locations along the longitudinal axis by D1 and D2 receptors, whereas a partial block by pure D1 receptor inhibition was only observed in DH. In contrast, pure D2 receptor inhibition did not change 6× 1:1 t-LTP in either DH, IH or VH.

Together, these results suggest that in all 3 regions along the longitudinal axis of the hippocampus (DH, IH, VH), low repeat 6× 1:1 t-LTP at SC-CA1 synapses is strictly dependent on endogenously released dopamine acting via combined D1- and D2-receptor signaling.

### Distinct effects of endogenously released dopamine on 6× 1:4 t-LTP along the longitudinal axis of the mouse hippocampus

6× 1:4 t-LTP was induced using otherwise identical conditions and firing sequence of presynaptic and postsynaptic cells as described above for 6× 1:1 t-LTP, but with a theta burst of 4 APs (intra-burst frequency: 200 Hz, **Fig. S2B**) replacing the single postsynaptic AP (compare ^23,24^).

In the absence of dopaminergic inhibitors, the magnitude of 6× 1:4 t-LTP was comparable at the 3 locations along the longitudinal axis of the hippocampus (**Fig. 3 A, C, E**). Of note, the pattern of D1 and D2 receptor effects in DH, IH, and VH was completely different from the effects observed for 6× 1:1 t-LTP.

**Figure 3:**
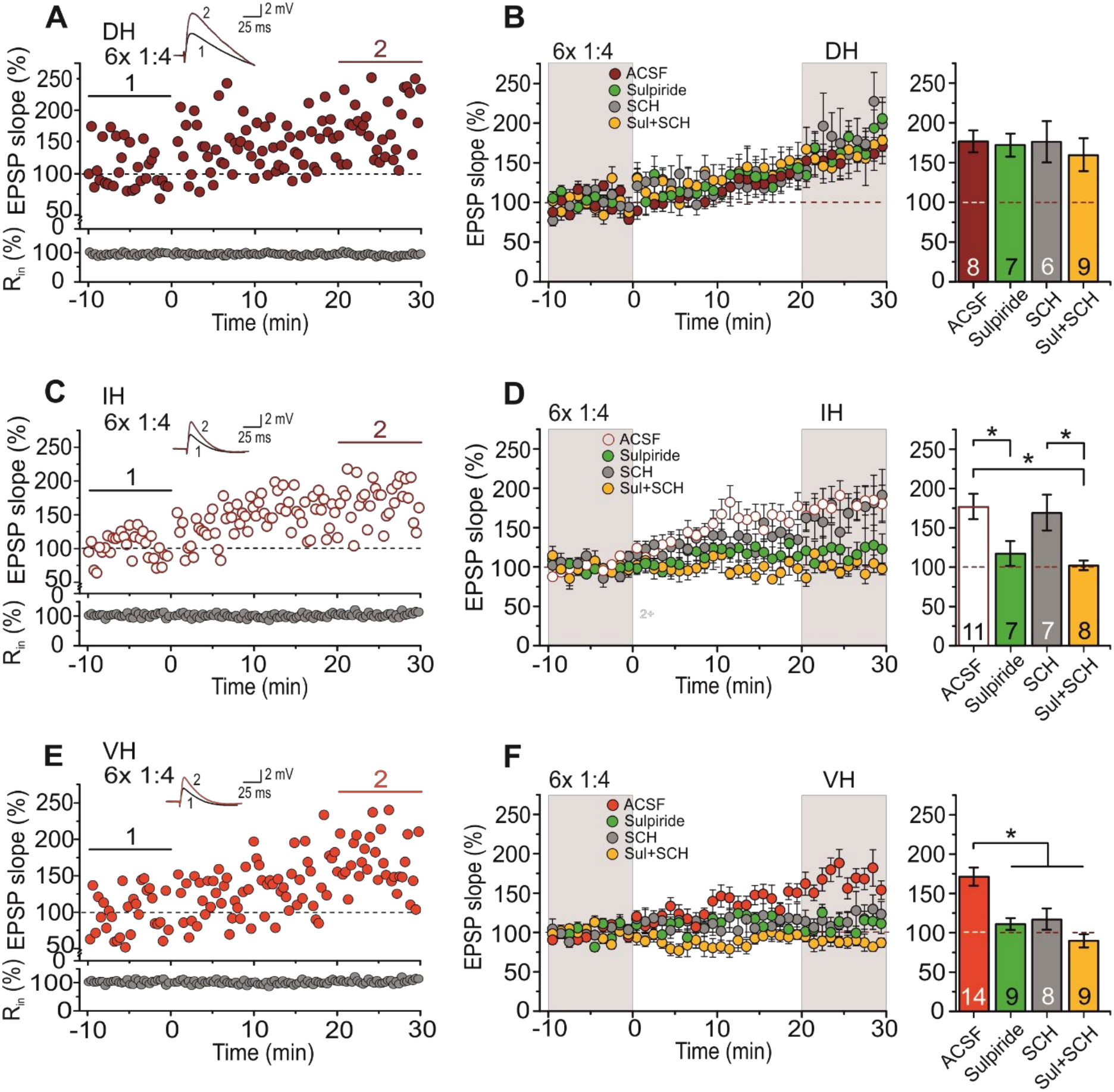
Contribution of dopamine receptor activation to regulation of low repeat 6× 1:4 t-LTP along the longitudinal axis of the hippocampus. All recordings were performed in CC mode, at -70 mV holding potential with +10 ms positive pairing of pre- and postsynaptic spikes. Typical time courses for 6× 1:4 t-LTP are shown for single pyramidal cells (PCs) in DH **(A)**, IH **(C)**, and VH **(E)**. Low repeat 6× 1:4 protocols for t-LTP induction were tested in the presence of the D1R antagonist SCH23390 (SCH, 10 μM, grey symbols), or the D2R antagonist Sulpiride (Sul, 10 μM, green symbols) compared to ACSF control (dark red symbols). Co-application of D1R and D2R antagonists is shown with orange symbols. **B)** 6× 1:4 t-LTP in CA1 PCs of DH in the presence of SCH23390 (10 µM; n=6/N=5), or Sulpiride (10 µM; n=7/N=4), or co-applied D1R and D2R antagonists (n=9/N=6) was not significantly reduced compared to ACSF controls (n=8/N=5). **D)** However, 6× 1:4 t-LTP in CA1 PCs in IH was significantly inhibited in the presence of Sulpiride (n=7/N=5), or by co-application of both antagonists (n=8/N=4) compared to ACSF controls (n=11/N=5), whereas SCH23390 alone (n=7/N=4) faild to block 6× 1:4 t-LTP induction. **F)** Also In VH, 6× 1:4 t-LTP in CA1 PCs was significantly blocked in the presence of SCH23390 (n=8/N=4) or Sulpiride alone (n=9/N=5), co-application of both antagonists completely blocked 6× 1:4 t-LTP (n=9/N=4) compared to ACSF controls (n=14/N=8). Time courses of t-LTP during 40 minutes of recording after t-LTP induction are represented on the left side. The number of recorded cells (n) is indicated in the bars. N: number of investigated animals. Data are shown as mean ± SEM. Multiple comparisons were performed with ANOVA using post hoc Tukey’s test, * p<0.05.

In DH slices, 6× 1:4 t-LTP was neither depending on D1 (176.79 ± 25.21%) nor on D2 receptor (172.82 ± 14.53%) signaling. Co-application of D1 and D2 receptor antagonists also failed to block 6× 1:4 t-LTP induction (159.97 ± 21.59%) compared to ACSF control (177.16 ± 13.83%, **Fig. 3B**).

In IH, isolated D2 receptor inhibition with Sulpiride strongly blocked 6× 1:4 t-LTP (117.31 ± 14.53%) compared to ASCF control (Control: 177.32 ± 16.28%; ANOVA F_(3, 29)_ = 5.303, P = 0.0049; post hoc Tukey test, P = 0.05, **Fig. 3D**). Similarly co-application of D1R and D2R antagonists completely blocked 6× 1:4 t-LTP (101.82 ± 6.40%, P = 0.0082, **Fig. 3D**), compared to ASCF control. Finally, 6× 1:4 t-LTP in IH remained unaffected when only blocking D1R signaling (169.28 ± 23.72%).

In VH, 6× 1:4 t-LTP was completely blocked either by selective D1R (117.22 ± 12.17%) or selective D2R (109.81 ± 7.81%) antagonists as well as by co-application of both receptor antagonists (89.48 ± 7.46%) compared to ACSF control (169.36 ± 12.74%; ANOVA F _(3, 36)_ = 10.79, P < 0.0001; post hoc Tukey test, P = 0.012, P = 0.0021, and P <0.0001, respectively, **Fig. 3F**).

Thus, in utmost contrast to DH, which does not require any DA signaling to establish 6× 1:4 t-LTP, the same t-LTP paradigm is compromised in VH as soon as any DA signaling (either via D1 or D2 receptors) is impaired. Interestingly, these distinctly different dependencies of 6× 1:4 t-LTP on DA signaling in DH vs. VH correlate with the strong differences between ventral and dorsal hippocampus functions in the rodent brain.

Overall, these results indicate that the postsynaptic burst firing during the 6× 1:4 protocol can overcome dependency of t-LTP on dopamine signaling in DH and IH. Thus, in DH, neither blockade of D1 or D2 receptors (or both) interferes with t-LTP, while in IH, the postsynaptic burst firing overcomes the dependency of t-LTP on D1 receptor-signaling. In contrast, the postsynaptic burst firing during the 6× 1:4 protocol seems to render t-LTP in VH sensitive to dopamine receptor inhibition.

### Effects of α1-adrenergic and β-adrenergic signaling on low repeat 6× 1:1 and 6× 1:4 t-LTP along the longitudinal axis of the mouse hippocampus

Given the clear detection of TH-positive catecholaminergic fibers in our hippocampal slices (**see Fig. 1 and Fig. S1**) and the developmentally regulated release of either DA and/or NA from these axons ^27,53^ we argued that also release of endogenous noradrenaline (NA) in our slices is likely. Thus, we next determined the sensitivity of both low repeat t-LTP protocols on signaling via α1- and β-adrenergic receptors under otherwise identical condition as described above for testing the effects of DA receptor inhibitors (**compare Figs. 2 and 3**). For inhibition of α1-adrenergic receptors, we applied 10 µM prazosin in the recording solution, whereas 10 µM propranolol (PPN) were used for inhibition of β-adrenergic receptor subtypes (β1-β3). The inhibitors were present in the recording chamber at least 10 min prior to the start of a recording and until the end of a t-LTP experiment.

#### 6× 1:1 t-LTP

In DH, inhibition of both α1-adrenergic receptors (prazosin) and β-adrenergic receptors (PPN) effectively inhibited t-LTP compared to ACSF control (Control: 185.62 ± 12.11% vs. prazosin: 112.88 ± 5.58%, and PPN: 135.74 ± 14.66%; ANOVA F _(2, 21)_ = 8.215, P = 0.0023; post hoc Tukey-test, P = 0.004, and P = 0.026, respectively, **Fig. 4A**). While in IH, there was a strong trend of prazosin as well as PPN towards reduced t-LTP this did not reach statistical significance (Control: 181.10 ± 18.36%, prazosin: 134.27 ± 11.49%, and PPN: 142.25 ± 15.10%, P = 0.111, **Fig.4C**). On the same vein, neither prazosin nor PPN changed t-LTP magnitude in VH (Control: 135,36 ± 7.34%, prazosin: 155.75 ± 19.43%, and PPN: 136.21 ± 20.20%, **Fig. 4E**).

**Figure 4:**
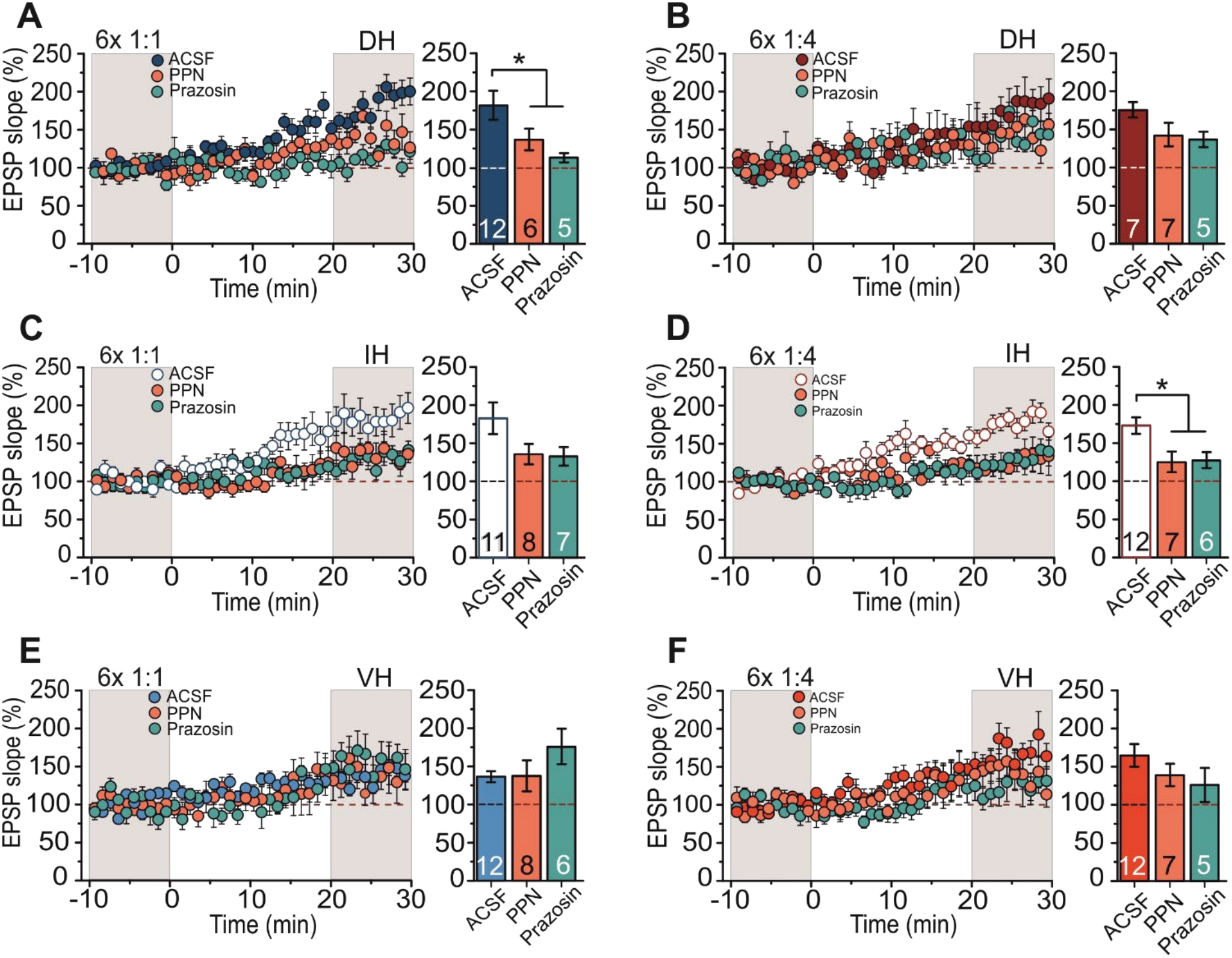
Contribution of adrenergic receptor activation to regulation of low repeat t-LTP along the longitudinal axis of the hippocampus. All recordings were performed in CC mode at -70 mV holding potential (compare Figs. 2 and 3). Low repeat 6× 1:1 and 6× 1:4 protocols of t-LTP induction were tested in the presence of the α1-adrenergic receptor inhibitor prazosin (10 μM; green symbols), or the β-adrenergic receptor inhibitor propranolol (PPN; 10 μM; orange symbols) compared to ACSF control (6× 1:4, blue symbols; 6× 1:4, red symbols). **A)** 6× 1:1 t-LTP in CA1 PCs of DH was significantly reduced in the presence of prazosine (n=5/N=3) or PPN (n=6/N=4) compared to ACSF control (n=12/N=7). **B)** 6× 1:4 t-LTP in CA1 PCs of DH was not significantly changed in the presence of prazosine (n=5/N=3), or PPN (n=7/N=4) compared to ACSF controls (n=7/N=5). **C)** 6× 1:1 t-LTP in CA1 PCs of IH remained unaffected in the presence of prazosine (n=7/N=5), or PPN (n=8/N=4) compared to ACSF control (n=11/N=7). **D)** 6× 1:4 t-LTP in CA1 PCs of IH was significantly reduced in the presence of prazosine (n=6/N=3), or PPN (n=7/N=4) compared to ACSF controls (n=12/N=7). E) 6× 1:1 t-LTP in CA1 PCs of VH was not affected neither in the presence of prazosine (n=6/N=4), nor of PPN (n=8/N=5) compared to ACSF controls (n=12/N=7). **F)** Similarly, 6× 1:4 t-LTP in CA1 PCs of VH remained also unaffected in the presence of prazosine (n=5/N=3), or PPN (n=7/N=4) compared to ACSF controls (n=12/N=7). Average time course of t-LTP over all cells during 30 minutes of recording after t-LTP induction is represented on the left side of each figure. The number of recorded cells (n) is indicated in the bars. N: number of investigated animals. Data are shown as mean ± SEM. Multiple comparisons were performed with one-way ANOVA followed by Tukey’s or Kruskal–Wallis test by Dunn’s post-hoc test., * p<0.05.

#### 6× 1:4 t-LTP

In DH and in VH, neither inhibition of α1-adrenergic receptors nor of β-adrenergic receptors significantly changed the magnitude of 6× 1:4 t-LTP (DH; Control: 173.22 ± 20.93%, prazosin: 137.83 ± 9.83%, and PPN: 143.31 ± 16.85%, **Fig. 4B** and VH; Control: 166.55 ± 14.56%, prazosin: 127.42 ± 18.50%, and PPN: 141.07 ± 15.37%, **Fig. 4F**). In contrast, prazosin or PPN both significantly inhibited 6× 1:4 t-LTP in IH compared to ACSF control (Control: 175.94 ± 9.83% vs prazosin: 126.62 ± 11.42%, and PPN: 127.07 ± 13.93%; Kruskal–Wallis test H_(3)_ = 9.643; P = 0.008, post hoc Dunn’s-test, P = 0.05, and P= 0.02, respectively, **Fig. 4D**).

In conjunction, these data reveal that inhibition of endogenous NA-signaling has less consequences for low repeat t-LTP magnitude than inhibition of endogenous dopamine signaling. Specifically, only 6× 1:1 t-LTP in DH and 6× 1:4 t-LTP in IH showed significantly decreased t-LTP magnitude in the presence of NA receptor antagonists, while both t-LTP paradigms were independent from NA signaling in VH.

### A critical time window for endogenously released dopamine in the extracellular space to regulate low repeat 6× 1:1 t-LTP efficacy

Our experiments with dopamine (DA) and noradrenaline (NA) receptor antagonists clearly showed that endogenously released dopamine/noradrenaline differentially regulate induction and/or expression of low repeat t-LTP (6× 1:1 and 6× 1:4) along the longitudinal axis of the hippocampus, with obvious differences regarding the role of DA and NA receptor subtypes. Of note, there undoubtedly exist endogenous sources of DA and NA in our slices (compare ^35^). These sources are the truncated axons of dopaminergic/noradrenergic projections that became visible through our TH staining (compare **Fig. 1** and **Fig. S1**). They can release DA/NA either spontaneously or in response to extracellular Schaffer collateral stimulation that most likely co-stimulates DA/NA fibers. However, since the DA/NA antagonists (**Figs. 2-4**) were present before and throughout the complete t-LTP recording, the critical time window for the presence of these neuromodulators to regulate the t-LTP remained elusive.

Therefore, we determined in the next series of experiments the critical time interval for extracellular dopamine presence to regulate low repeat 6× 1:1 t-LTP. For these experiments we used hippocampal slices of IH, which was also the standard preparation used in most of our previous STDP experiments (e.g. ^23,35,36^. Experiments were performed in brain slices from transgenic Ai39-TH-Cre mice (compare Methods) expressing the EYFP-tagged halorhodopsin NpHR3.0 selectively in TH-positive neurons of the brain (**Fig. 5B**). In these double-transgenic mice, illumination of hippocampal slices with white light (380-800 nm) hyperpolarizes TH-positive fibers thereby blocking DA/NA release. In our experiments, this leads to DA washout from hippocampal slices due to continuous perfusion of the recording chamber during our electrophysiological recordings. Since DA depolarizes the RMP and increases the AP firing frequency in CA1 PCs (compare ^35^), the time course of DA depletion in the extracellular space can be monitored in our whole cell recordings as hyperpolarization of the RMP and reduced AP firing frequency in response to steps of depolarizing current injection (**Fig. 5C and D**). Maximum RMP hyperpolarization occurred roughly 5 min after the onset of sustained illumination, reaching approximately -63 mV in CA1 PCs from Ai39-TH-Cre mice, whereas WT cells remained stable at around -60 mV throughout recording. This hyperpolarization reliably recovered when illumination was stopped (**Fig. 5C**). To further correlate this effect with DA depletion in the extracellular space, we monitored changes in the AP firing frequency of CA1 PCs in response to steps of depolarizing current injections (20-180 pA). We observed that 10 min optogenetic stimulation in slices from Ai39-TH-Cre mice reduced the AP firing frequency in CA1 PCs to a similar extent as incubation of hippocampal slices with a cocktail of D1R and D2R antagonists (10 µM SCH23390; 10 µM Sulpiride), when both groups were compared to WT slices recorded in ACSF control (**Fig.5D**). At 180 pA current injection, the AP firing frequency was 30.19 ± 1.36 Hz in WT slices superfused with ACSF control, 11.77 ± 1.10 Hz in light stimulated Ai39-TH-Cre mouse slices, and 18.85 ± 0.96 Hz in WT slices after combined D1R and D2R blockade, showing a significant reduction in AP firing frequency (ANOVA F _(2, 40)_ = 48.36, P < 0.0001, post hoc Tukey test for ACSF control vs. Ai39-TH-Cre, P< 0.0001, and ACSF control vs D1R+D2R blockade, P< 0.0001, **Fig. 5D)**. This suggests that the reduction in AP firing frequency of CA1 PCs in optogenetically stimulated Ai39-TH-Cre mouse slices is due to extracellular DA depletion. We next tested the effect of optogenetic DA/NA depletion on 6× 1:1 t-LTP. In Ai39-TH-Cre mice, optogenetic stimulation of eNpHR3.0-mediated silencing (ON), starting 10 min before STDP induction, completely blocked 6× 1:1 t-LTP compared to non-illuminated slices (OFF; 145.54 ± 11.44% vs. ON; 93.72 ± 6.42%; unpaired Student’s t-test, t(17) = 4.29, p = 0.0005; Fig. 5E). This result is consistent with the inhibition of 6× 1:1 t-LTP observed upon combined D1/D2 receptor blockade (see **Fig. 2D**). Importantly, when exogenous DA (20 µM) was added to the ACSF during STDP recordings in Ai39-TH-Cre mouse slices in the presence of light stimulation (ON), 6× 1:1 t-LTP was fully rescued (Ai39-TH-Cre**_ON_**: 92.28 ± 5.58% vs. Ai39-TH-Cre **_ON_** + DA: 175.25 ± 24.50%; unpaired Student’s t-test, t_(18)_ = 4.69, p = 0.0002; **Fig. 5F**). This strongly suggests that extracellular DA depletion was causal for the inhibited t-LTP during silencing of the catecholaminergic fibers.

**Figure 5:**
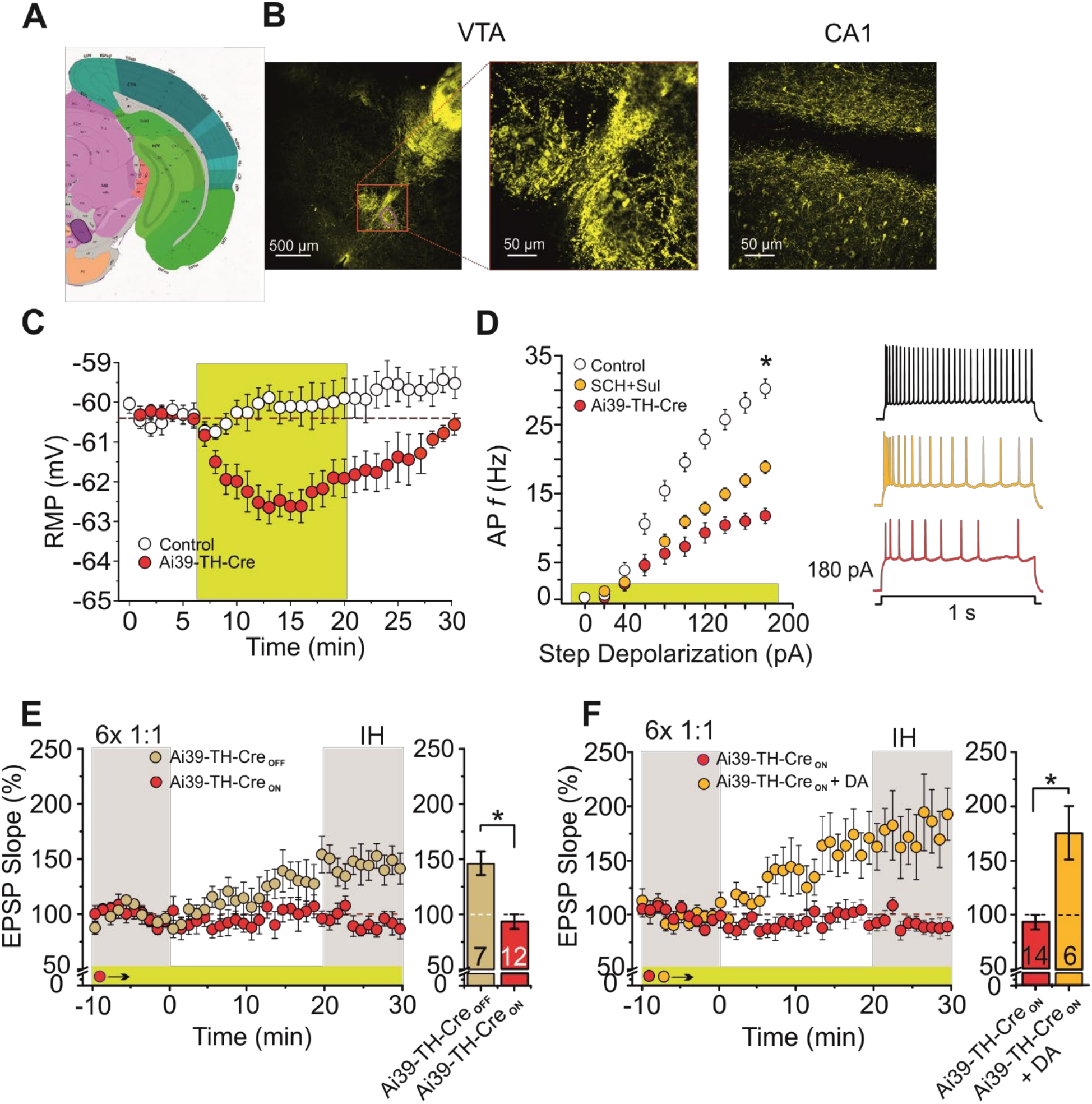
The effects of optogenetically inhibited dopamine/noradrenaline release on excitability and t-LTP efficacy in CA1 pyramidal cells of intermediate hippocampal slices. **A)** Location of the VTA (highlighted in purple) in coronal mouse brain slices (Ref.: Lein et al., 2007). **B)** EYFP expression pattern in the VTA region of a Ai39-TH-Cre mouse (see Methods) in coronal slices. Low-magnification overview of the VTA (5×; left); the red box outlines the VTA in both hemispheres. Higher magnification of the boxed VTA region (40×; middle) and EYFP expression in the hippocampal CA1 region (40×; right). **C)** Results of whole cell patch clamp recordings from CA1 PCs in IH hippocampal slices from Ai39-TH-Cre or WT mice. The graph shows alterration in resting membrane potential (RMP) after start of white light exposure (380-800 nm, sweeps 20-70, indicated by area shaded in yellow) compared to baseline (no illumination, sweeps 0-20; each dot represents binned data from 3 sweeps over 1 minute). Time course of RMP changes recordedfrom WT slices (control; (n=7/N=4, white dots) and Ai39-TH-Cre slices (n=12/N=6, red dots). Note the peak hyperpolarization 5 min after start of optogenetic stimulation, indicating the full effect of DA release inhibition and DA washout through the bath perfusion. **D)** Action potential (AP) firing frequency in response to different depolarizing current steps, recorded in CA1 PCs in WT mice in ACSF control (n=21/N=13, open symbols), WT mice in the presence of co-applied D1R (SCH23390; SCH; 10 μM) and D2R (Sulpiride; Sul; 10 μM) inhibitors (SCH+Sul: n=13/N=9; yellow symbols), and Ai39-TH-Cre mice >5 min min after start of optogenetic stimulation (n=9/N=3, red symbols). Note the significantly higher AP firing frequency in WT CA1 PCs in ACSF control, compared to WT in the prescence of co-applied D1R and D2R inhibitors, and compared to Ai39-TH-Cre slices during illumination (>5 min). Insets: AP firing in CA1 PCs in response to 1s long 180 pA-depolarizing current injections. **E)** Optogenetic inhibition of dopamine release starting with baseline recording (-10 min) blocked 6× 1:1 t-LTP in Ai39-TH-Cre**_ON_** slices (light on, red symbols, n=12/N= 6), compared to Ai39-TH-Cre mouse **_OFF_** slices (no light, brown symbols, n=7/N=3). **F)** Application of exogenously added dopamine (20 µM) starting 10 min before executing the STDP protocol rescued 6× 1:1 t-LTP (yellow symbols, n=6/N=3) in Ai39-TH-Cre **_ON_** slices compared to ACSF control (red symbols, n=14/N=7). The number of recorded cells is indicated (n) in the bars. N = number of investigated animals. Unpaired Student’s t-test or one-way ANOVA followed by Tukey’s test used for multiple comparisons were performed. Data are shown as mean ± SEM, * p<0.05. Areas shaded in yellow indicate time window of illumination.

Together, these results validate that 5 min optogenetic silencing of DA release in Ai39-TH-Cre mouse slices sufficiently depletes the extracellular DA concentration in the CA1 region to prevent effects of endogenously released DA on excitability and t-LTP of CA1 PCs.

After establishing the time course and efficacy of DA depletion in the extracellular space in response to optogenetic silencing of catecholaminergic fibers in brain slices of Ai39-TH-Cre mice, we finally analyzed whether there exists a critical time window for DA presence in the extracellular space to promote 6× 1:1 t-LTP in CA1 PCs. To this aim we induced 6× 1:1 t-LTP while starting the optogenetic silencing of DA/NA fibers at different time points during the STDP recording. Optogenetic silencing started either with the beginning of baseline EPSP recording (at -10 min; “Start”), at the time point of delivery of the STDP paradigm (at 0 min; “Induction”), 10 min after STDP induction (at +10 min; “Early expression”), or 20 min after STDP induction (at +20 min; “Late expression”). In all 4 groups, optogenetic silencing was continued until end of t-LTP recording. Taking into consideration the delay until maximum DA/NA depletion of roughly 5 min after start of optogenetic stimulation (compare **Fig. 5C**), DA and NA was absent during the STDP induction paradigm only in the “Start” group, and this depletion was already complete at -5 min. Likewise, in the “Induction” group, the extracellular DA/NA was reduced to an ineffective concentration within 5 min after STDP induction (at +5 min). Accordingly, DA/NA depletion became effective for the groups “Early expression” at +15 min and “Late expression” at +25 min after start of illumination (compare **Fig. 6A**).

**Figure 6:**
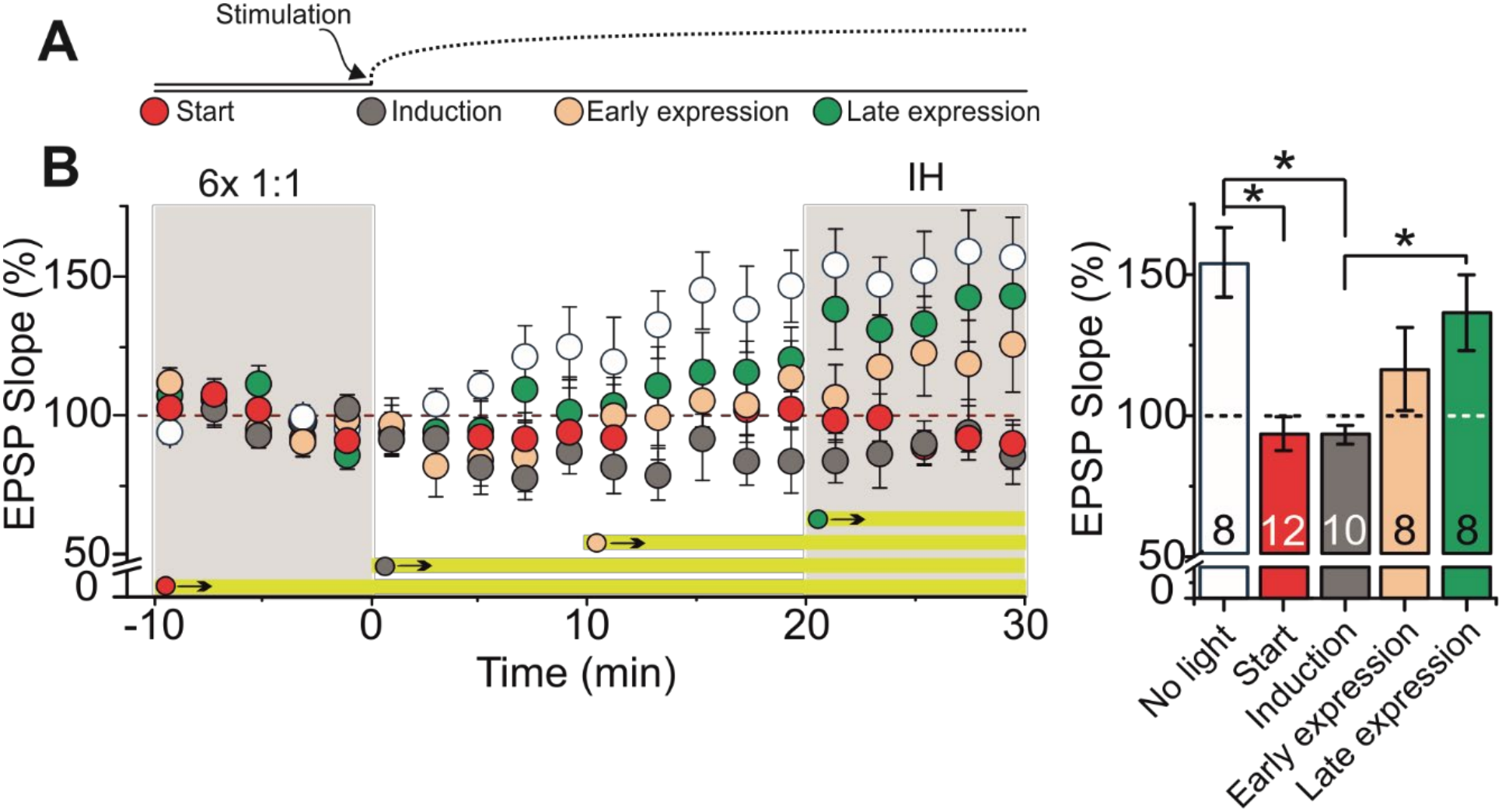
The effect of optogenetically inhibited dopamine/noradrenaline release on t-LTP magnitude depends on the starting point of DA/NA depletion. Patch clamp whole cell recordings were performed in hippocampal slices fromAi39-TH-Cre mice. Cells were recorded in CC mode at -70 mV holding potential. White light illumination (380-800 nm) started at different time points during recording. Maximum DA/NA depletion is complete 5 min after start of illumination (compare Fig. 5C **and D**). Yellow shading indicates time line of illumination for each condition. **A)** Time line of illumination for the different groups: at the beginning of EPSP recording -10 min before STDP paradigm (“Start”: red symbols), with start of STDP induction (“Induction”, grey symbols), 10 min after STDP induction (“Early expression”, orange-beige symbols), and 20 min after STDP induction (“Late expression”, green symbols). **B)** The number of animals/recordings for the 6× 1:1 protocol were: Ai39-TH-Cre animals (no light; Ai39-TH-Cre animals _off_): n=8/N=6; “Start” group: n=12/N=10; “Induction” group: n=10/N=7; “Early expression”: n=8/N=6; “Late expression: n=8/N=5). Left: time course of t-LTP during 30 min of recording after STDP induction. Each dot represents binned data from 6 sweeps over 2 min. Right: Average magnitude of t-LTP. The number of recorded cells is indicated (n) in the bars. N = number of investigated animals. Data are shown as mean ± SEM. Multiple comparisons were performed with Kruskal–Wallis test using Dunn’s post-hoc test, * p<0.05.

#### Results for 6× 1:1 t-LTP

The group “Start” showed 30 min after delivering the STDP induction paradigm complete block of t-LTP (93.72 ± 6.42%) compared to the “no light” control (154.1 ± 13.09%; Kruskal–Wallis test H_(5)_ = 20.12; P = 0.0005, post hoc Dunn’s-test, P = 0.014, **Fig. 6B**). Considering the 5 min delay between “light on” and “DA depleted” (compare **Fig. 5**), this result means that presence of DA until -5 min before STDP induction is not sufficient to establish t-LTP. Also the group “Induction” showed no t-LTP (87.25 ± 9.51%, P = 0.0014). Considering again the delay in DA depletion, this means that the presence of DA/NA until only +5 min after STDP induction is not sufficient to obtain successful t-LTP. Interestingly, this group even showed a trend towards t-LTD. The group “Early expression” with complete DA/NA depletion no earlier than at +15 min showed a trend towards t-LTP that did not reach statistical significance (117.00 ± 14.47%). Only the group “Late expression” with efficient DA/NA depletion at +25 min after STDP induction showed significant t-LTP (137.3 ± 13.06%, **Fig. 6B**). Taken together, these results suggest that the critical time window for DA/NA presence to allow 6× 1:1 t-LTP lasts approximately from -5 min to +15 min of STDP induction. More specifically, considering that in the “Induction” group endogenous DA/NA is unaffected at the timepoint of applying the STDP stimulus (at 0 min) and the DA/NA concentration decreases only thereafter, reaching ineffective values at +5 min, our results indicate that DA/NA presence during STDP stimulation is not sufficient to allow sucessful induction of 6× 1:1 t-LTP. A similar time course for dependence of t-LTP on DA/NE depletion was observed for 6× 1:4 t-LTP (see **Supplementary Fig. S3**).

Overall, this series of optogenetic experiments suggests that the presence of endogenously released DA during delivery of the STDP protocol is not sufficient to obtain 6× 1:1 t-LTP. Rather, endogenously released DA must be present during a time window ranging from +5 to +15 min after executing the STDP protocol to allow successful induction of 6× 1:1 t-LTP.

## DISCUSSION

We aimed at identifying a critical time window of endogenous catecholamine release for induction of low repeat t-LTP at Schaffer collateral CA1 synapses of in the mouse hippocampus.

First, we showed that catecholaminergic fibers are present in all hippocampal subfields (CA1, CA3, DG) along the longitudinal axis of the hippocampus (DH, IH, VH) in juvenile (4 weeks old) mice, and further increase innervation density until 8-15 weeks of age.

Using D1 and D2 receptor antagonists, our experiments revealed that canonical 6× 1:1 t-LTP is strictly dependent on intact dopamine signaling in all areas along the septo-temporal hippocampal axis, while postsynaptic burst firing during the 6× 1:4 protocol overcomes this requirement for DA signaling for t-LTP in DH.

By means of α- and β-adrenergic antagonist application, we showed that endogenously released NA is less efficient in modulating low repeat t-LTP than endogenously released DA.

Importantly, our results obtained with optogenetic silencing of endogenous dopamine release revealed that the presence of DA is mandatory during a critical time window of 5-15 min after STDP induction to gate 6× 1:1 t-LTP.

### Density of TH positive fibers in the CA1 region along the septo-temporal axis of the mouse hippocampus

Since we aimed at investigating the role of endogenous dopamine (DA) and noradrenaline (NA) release on STDP at SC-CA1 synapses, it was important to identify the termination zones of DA/NA releasing fibers in the hippocampal subfields (CA1, CA3, DG) along the longitudinal axis of the mouse hippocampus. We used TH immunostainings to identify all catecholaminergic fibers in the hippocampus. Additional expression of the NA marker enzyme DBH could identify neurons that can convert DA to NA. However, since DBH positive neurons can release both DA and NA, the released catecholamine from TH positive terminals can in any case only be indirectly determined by specific DA and NA receptor antagonist effects.

Our TH staining results revealed approximately twofold higher fiber densities in the CA1 area (i.e., pyramidal cell layer including stratum oriens and proximal stratum radiatum; compare **Fig. 1**) of DH compared to IH and VH in juvenile (4 weeks old) and young adult (8-15 weeks old) mice. Likewise, in the CA3 region TH fiber density was also higher in DH than in IH/VH for adult mice, whereas in juvenile animals, TH fiber densities were only significantly different between DH and IH (compare **Fig. S1**). In DG, we observed no significant differences of TH fiber densities along the septo-lateral axis at either age. Of note, there was only for DH a trend towards higher TH fiber densities in 8-15 vs. 4 weeks old mice for all subregions (CA1, CA3, DG), suggesting a largely comparable innervation density of catecholaminergic fibers at 4 and 8-15 weeks of age. Together, our results indicate highest catecholaminergic innervation density in the CA1 subfield in DH, IH, and VH, allowing us to subsequently investigate the modulation of t-LTP at SC-CA1 glutamatergic synapses by *endogenously released* DA and NA. This verification was important, since many previous studies on DA/NA innervation stemmed from rats or from juvenile (4 weeks old) instead of adult mice. DA input to the dorsal hippocampus was formerly attributed mainly to sparse projections from the ventral tegmental area (VTA), while norepinephrine was thought to originate primarily from the locus coeruleus (LC). Moreover, VTA dopaminergic inputs to the CA1 region were previously reported to primarily target the stratum oriens ^54–56^. However, experiments employing optogenetic stimulation of dopamine release from VTA projections to the hippocampus reported comparable innervation density by dopaminergic terminals in CA1 in stratum oriens and stratum radiatum that modulated synaptic transmission at SC-CA1 synapses ^57^. The VTA inputs in dorsal CA1 region were recently shown to encode reward information, whereas LC inputs encode novelty and kinematic information, with both inputs likely contributing to differential modulation of hippocampal activity during behavior and learning^58^.

In summary, the catecholaminergic innervation pattern we observed in the CA1 pyramidal cell layer, stratum radiatum, and stratum oriens of mice is consistent with previous results. However, whether these fibers release DA, NA, or both, and whether a given individual catecholaminergic fiber projects from LC or VTA to the hippocampus cannot be concluded from fiber stainings.

### Mechanisms of dopamine and noradrenaline actions on t-LTP

Dopaminergic modulation of LTP and STDP has been thoroughly investigated at hippocampal and other central glutamatergic synapses (see e.g. ^30,32,39,51,52,57,59–67^. More specifically, dopamine mediated effects on modulation of LTP and STDP at SC-CA1 synapses of the hippocampus have been addressed previously ^23,35,51,57,68–71^. However, the time course of endogenously released dopamine that is required to gate STDP remained poorly understood. Of note, explaining dopamine actions in reward or punishment learning requires that also delayed release of dopamine (by tens of seconds or even minutes) can still potentiate a previously LTP-stimulated glutamatergic synapse.

### Effects of endogenously released dopamine on 6× 1:1 t-LTP at SC-CA1 synapses

Our experiments with selective D1 receptor (R) and D2R-antagonists revealed that low repeat t-LTP induced with the 6× 1:1 STDP protocol (duration: 10 s) at SC-CA1 synapses is strictly dependent on dopamine signaling in DH, IH, and VH (**Fig. 2**). Complete block of 6× 1:1 t-LTP was only observed when D1R and D2R antagonist were co-applied. Similarly, also canonical t-LTP induced by ten times higher repeat numbers (i.e., 70× 1:1 t-LTP; duration: 2.5 min) relied on intact DA-signaling ^35,36^. Since these previous and the current recordings were performed in the presence of picrotoxin, dopaminergic modulation of fast GABAergic inhibition within the CA1 circuitry cannot account for the DA-dependency of 6× 1:1 t-LTP. This suggests that direct effects on glutamatergic SC-CA1 synapses underly the t-LTP promoting effects of DA. As we reasoned previously, the source of endogenous DA in our recordings are truncated catecholaminergic axons projecting from VTA, LC, or Substantia Nigra pars compacta (SNpc) to the hippocampus that are co-stimulated with Schaffer collateral axons by our extracellular stimulation electrode ^23,35,36^. The presence of these truncated fibers in the CA1 region is proven by our TH immunostaining results (**Fig. 1**). As we showed earlier, 6× 1:1 t-LTP is i) induced by Ca^2+^-influx through postsynaptic NMDA receptors and L-type VGCC, ii) requires postsynaptic insertion of cp-AMPA receptors, iii) ongoing test stimulation after executing the STDP paradigm, and iv) is expressed by presynaptic enhancement of glutamate release ^23^. From these previous results, we reasoned that the requirement for the ongoing test stimulation to obtain 6× 1:1 t-LTP might involve sustained DA release from catecholaminergic terminals after applying the STDP protocol. This interpretation is consistent with our results obtained with optogenetic inhibition of DA release in the current study (compare **Figs. 5 and 6** and discussion below). However, it cannot be excluded that DA is in part also released spontaneously from dopaminergic terminals or via glutamate induced depolarization.

A comparable NMDAR-dependent, cp-AMPAR-dependent, and dopamine-dependent timing-LTP at SC-CA1 synapses that requires retroactive application of *exogenous* dopamine for several minutes after induction of STDP has been suggested by others ^51,69^. Whereas these authors elegantly showed that delayed application of *exogenous* DA is able to gate 100x 1:1 t-LTP (duration of STDP stimulation: 490 sec), our current results reveal that *endogenously released* DA from calecholaminergic fibers contributes to gating of the 6× 1:1 t-LTP (duration of STDP stimulation: 10 sec; further discussed in section “*Critical time window for endogenous DA in 6× 1:1 t-LTP*” below”). This difference between 6× 1:1 and 100x 1:1 t-LTP might be related to blocked GABA-A receptor mediated inhibition in our current and in previous studies ^23^, whereas GABA-A receptor mediated inhibition was intact in the studies from the Paulsen lab ^51,69^.

### Effects of endogenously released dopamine on 6× 1:4 t-LTP

Our experiments revealed that in DH the postsynaptic burst firing of 4 action potentials in CA1 neurons rendered t-LTP induced with the 6× 1:4 STDP protocol (duration: 10 s; within-bursts AP frequency: 200 Hz) completely independent from dopamine (DA) signaling. In contrast, 6× 1:4 t-LTP remained sensitive to DA signaling in IH and VH (compare **Fig. 3**). Moreover, whereas in IH, DA effects were dominated by D2R activation, experiments in VH showed additional dependence on D1R signaling. We have shown previously ^23^ that 6× 1:4 t-LTP induction at SC-CA1 synapses in IH depends on activation of postsynaptic mGluR_1,5_-receptor mediated Ca^2+^-release from internal stores. As in case of 6× 1:1 t-LTP, also the development of 6× 1:4 t-LTP requires ongoing test stimulation after applying the STDP protocol, leading to Ca^2+^ influx through transiently inserted cp-AMPA receptors ^23^. Lastly, 6× 1:4 t-LTP expression is mediated by postsynaptic insertion of new Ca^2+^-<u>impermeable</u> AMPA receptors. In this sequence of events, we previously reasoned that in IH postsynaptic D2R activation during ongoing test stimulation might aid insertion of new AMPA receptors or facilitate Ca^2+^ release from internal stores. The former interpretation is supported by recent optogenetic experiments showing that decreased DA release leads to reduced expression of AMPA receptors in CA1 neurons (see e.g. ^72^. This interpretation is consistent with our results obtained with optogenetic inhibition of DA release (compare **Fig. S3** and discussion below). While we cannot exclude that DA signaling is also enhancing Ca^2+^ release from the ER in our experiments, thereby supporting induction of t-LTP within the first 5 min after applying the STDP protocol, the requirement for ongoing DA release until +5 to +15 min after STDP stimulation (compare **Fig. 6**) is speaking in favor of DA being involved in the expression mechanism of 6× 1:1 t-LTP. This might happen through insertion of new postsynaptic AMPA receptors ^23,72^. Interestingly, higher repeat numbers of our theta burst protocol (i.e. 35× 1:4 stimulation, duration: 70 sec) recruit postsynaptic BDNF release and signaling for t-LTP expression at SC-CA1 synapses in IH, whereas the DA-dependence is lost in response to this protocol (compare ^44,73^). In contrast, low repeat 6× 1:4 t-LTP in IH is not BDNF-dependent ^23^ and retains dependence on DA signaling (compare **Fig. 3D**). In conjunction with similar observation in previous studies ^20,38^ these results suggest that actions of neuromodulatory transmitters and neuropeptides in t-LTP critically depend on the specific STDP paradigm that is investigated. Moreover, our current results suggest that low repeat (6×) theta-burst 1:4 t-LTP is less uniformly dependent on endogenously released DA than canonical t-LTP induced by 1:1 pairing of pre- and postsynaptic APs (see **Fig. 2 and 3**).

### Effects of endogenously released noradrenaline on low repeat t-LTP

As explained above, the presence of catecholaminergic fibers, which are known to project from VTA and LC to CA1 (see e.g. ^58^), could lead to release of dopamine (DA), noradrenaline (NA) or both. Therefore, we additionally tested NA antagonist effects on 6× 1:1 t-LTP and 6× 1:4 t-LTP. Although both protocols showed in the presence of α-adrenergic (Prazosin) and β-adrenergic (Propranolol) receptor antagonist a trend towards reduced t-LTP magnitude along the septo-temporal axis of the hippocampus, significantly impaired t-LTP was only observed for 6× 1:1 t-LTP in DH and 6× 1:4 t-LTP in IH (compare **Fig. 4**). Moreover, only 6× 1:1 t-LTP in VH remained completely unaffected by NA antagonist application. Considering the complete inhibition of 6× 1:1 t-LTP in DH, IH, and VH by combined D1R and D2R antagonism, compared to the rather modest effects of α-adrenergic and β-adrenergic antagonists, this leads us to suggest that DA dominates the effects of endogenously released catecholamines on low repeat t-LTP in CA1 pyramidal cells under our experimental conditions. However, NA signaling seems to have more prominent effects on STDP modulation at neocortical glutamatergic synapses, especially when agonists are *applied exogenously* (see e.g. ^39^; reviewed e.g. in ^34,37,74^). Since our experimental design addressed the role of focal or even synaptic release of endogenous DA/NA at physiological concentrations, our experiments might better approximate VTA or LC activity induced effects of DA/NA that occur during LTP *in vivo*.

### Critical time window for <u>endogenous</u> dopamine in low repeat t-LTP

Neuromodulation by dopamine (DA), noradrenaline (NA), acetylcholine (ACh) and other transmitters is considered to regulate the efficiency of learning and memory formation *in vivo* (for recent reviews see e.g., ^10,75^. More specifically, DA is known to shape reward or punishment induced memory formation (see e.g. ^45,76,77^). Given the relatively physiological levels (with respect to frequency and duration of stimulation) of electrical activity used in STDP paradigms to induce t-LTP, it is believed that this type of LTP might resemble memory relevant synaptic plasticity processes *in vivo* ^37,78,79^. If such a role of dopamine modulated STDP in memory formation would be correct, it raises two fundamental questions. First, how can a short STDP-like stimulus as used in our low repeat t-LTP experiments (duration 10 s) induce sufficient depolarization and Ca^2+^ elevation to trigger long-lasting plasticity? Secondly, how can a delayed dopamine-mediated reward or punishment signal triggered by an STDP induced learned behavior retroactively modulate the efficacy of this STDP (known as the “distal reward problem”)?

While the first question has been addressed by the elegant studies of Magee and colleagues (e.g. ^80–82^, the second question was recently focused on by others (see e.g. ^51,69,83,84^). These authors showed that delayed (tens of seconds to min) application of *exogenous* dopamine can convert a recent STDP stimulation into long-lasting potentiation. Our experiments with optogenetic inhibition of DA release (**Figs. 5 and 6**) aimed to show whether a similar effect can be observed with physiological dopamine release from catecholaminergic fibers. For these experiments, we used slices from IH, which show DA-sensitive t-LTP for both low repeat STDP protocols (6× 1:1 and 6× 1:4 t-LTP).

#### 1.) Critical time window for optogenetic inhibition of 6× 1:1 t-LTP

Considering the 5 min delay between start of light-induced silencing of DA terminals and sufficient depletion of extracellular DA (compare **Fig. 5C**), we could narrow down the critical time window for DA presence to allow t-LTP ranging from approximately -5 min to maximally +15 min relative to applying the STDP paradigm (at 0 min for 10 s, compare **Fig. 6**). Moreover, the absence of t-LTP observed for the “Induction” group, where DA is completely depleted no earlier than at +5 min, suggests that DA presence before STDP stimulation, during delivery of the STDP paradigm, and until roughly +3 to +5 min is insufficient to obtain 6× 1:1 t-LTP. The +3 min timepoint is estimated from the observation that i) the DA-dependent hyperpolarization of the RMP (see **Fig. 5C**) is already ∼70% complete at +3 min after starting optogenetic silencing of DA release, and the consideration that ii) extracellular DA levels need to fall just below a critical threshold that is insufficient to support 6× 1:1 t-LTP. This critical threshold might be reached already earlier than exactly at +5 min. Importantly, our observation that *exogenously* added DA (20 µM) could rescue the block of 6× 1:1 t-LTP observed with optogenetic silencing of catecholaminergic fibers (compare **Fig. 5F**) indicates that endogenously released DA rather than NA is the regulator of 6× 1:1 t-LTP.

Our finding that endogenously released extracellular DA must be available in a time window ∼ +3 to +5 min after completion of the STDP paradigm to allow 6× 1:1 t-LTP (see **Fig. 6**) is supported by previous work. Thus, Brzosko and coworkers ^51^ could show that an STDP paradigm (i.e., 100x 1:1 @ 0.2 Hz; duration: 490 s) that would normally induce t-LTD, can be converted into t-LTP by application of *exogenous* DA starting 10 min after completing the STDP protocol. Interestingly, while their approach is reciprocal to our experiments in the current study (i.e. no manipulation of endogenous DA release around the timepoint of STDP induction, but addition of *exogenous* DA 10 min after STDP induction), their observation that retroactive activation of DA signaling can shape the direction of plasticity (LTD => LTP) is consistent with our results in the current study. Importantly, while in our experiments the presence of DA at +3 to +5 min after STDP stimulation is necessary – it is not sufficient to secure expression of 6× 1:1 t-LTP. Instead DA needs to be present until at least +15 min after STDP stimulation to obtain 6× 1:1 t-LTP (compare **Fig. 6**). Overall, these results suggest that the presence of endogenously released DA at SC-CA1 synapses in a time window ranging from roughly +5 to +15 min after stimulation is mandatory for successful expression of 6× 1:1 t-LTP. Further, our current and previous findings ^23^ indicate that ongoing test stimulation of a previously STDP stimulated synapse enables endogenous DA release, leading in turn to cp-AMPA receptor stimulation and/or extended postsynaptic Ca^2+^ transients, thereby facilitating t-LTP expression. Of note, Paulsen and coworkers have recently suggested that DA induced cAMP signaling might pave the way for their STDP protocol to convert early t-LTP into protein synthesis-dependent late LTP ^69^, with the interesting implication that STDP and protein synthesis-dependent long-term memory might in fact be mechanistically connected.

#### 2.) Critical time window for optogenetic inhibition of 6× 1:4 t-LTP

Since 6× 1:4 t-LTP in IH showed a similar DA-dependence as the canonical 6× 1:1 t-LTP (compare **Figs.2 and 3**), we were interested to learn about the critical time window for DA presence also for this theta burst form of low repeat t-LTP. Along the lines with the considerations described above for the 6× 1:1 t-LTP the critical time window of DA presence also started at -5 min before delivery of the STDP stimulus. However, in contrast to the canonical 6× 1:1 protocol, the theta burst 6× 1:4 protocol does not yield full recovery to control levels of t-LTP in the “Late expression” group when extracellular DA depletion is completed only at +25 min after STDP induction. This seems to indicate that 6× 1:4 t-LTP requires ongoing DA release after completed LTP expression. Answering this question is for technical reasons complicated with our silencing approach. Due to the relatively long washout of endogenously released DA after catecholaminergic fiber silencing (∼5 min), and the even more slowly recovery of extracellular DA levels after stopping the optogenetic silencing (>15 min; compare **Fig. 5C**), full recovery of extracellular DA to control levels was not possible on the time line (from -10 to +30 min) of the t-LTP experiments in our study.

## CONCLUSIONS

Our results establish a critical time window (ranging from +5 to +15 min after low repeat STDP stimulation) for the presence of endogenously released DA to instruct expression of 6× 1:1 timing-LTP at SC-CA1 hippocampal synapses of adult mice. Moreover, the presence of endogenously released DA during our STDP stimulation (for 10 sec duration at 0 min) is not sufficient to allow induction and expression of 6×1:1 t-LTP. Provided that low repeat t-LTP protocols would mimic synaptic stimulation patterns during learning *in vivo*, these results might explain why delayed punishment or reward signals that are mediated by DA release can strenthen memory formation.

## Acknowledgements

The authors want to thank Angela Jahn, Annika Ritter, Regina Ziegler, Susan Böse for excellent technical assistance.

## Contributions

Conceptualization: V.L., E.E., B.K.; Methodology: V.L., T.M., E.E., B.K.; Investigation and formal analysis: B.K.; E.E., and V.L; Writing: V.L., B.K., and E.E.; Funding Acquisition: V.L..; Resources: V.L.; Supervision: E.E. T.M. and V.L..

## Limitations of the study

In the present study, only male mice where investigated due to the already very large number of groups required for investigating 2 different t-LTP paradigms across 3 hippocampal regions, and 4 selective antagonists required for every group. Since TH immunostaining identifies dopamine and noradrenaline synthetizing cells, we could not manipulate dopamine and noradrenaline release separately in our optogenetic recordings.

## SUPPLEMENTARY FIGURES

**Figure S1:**
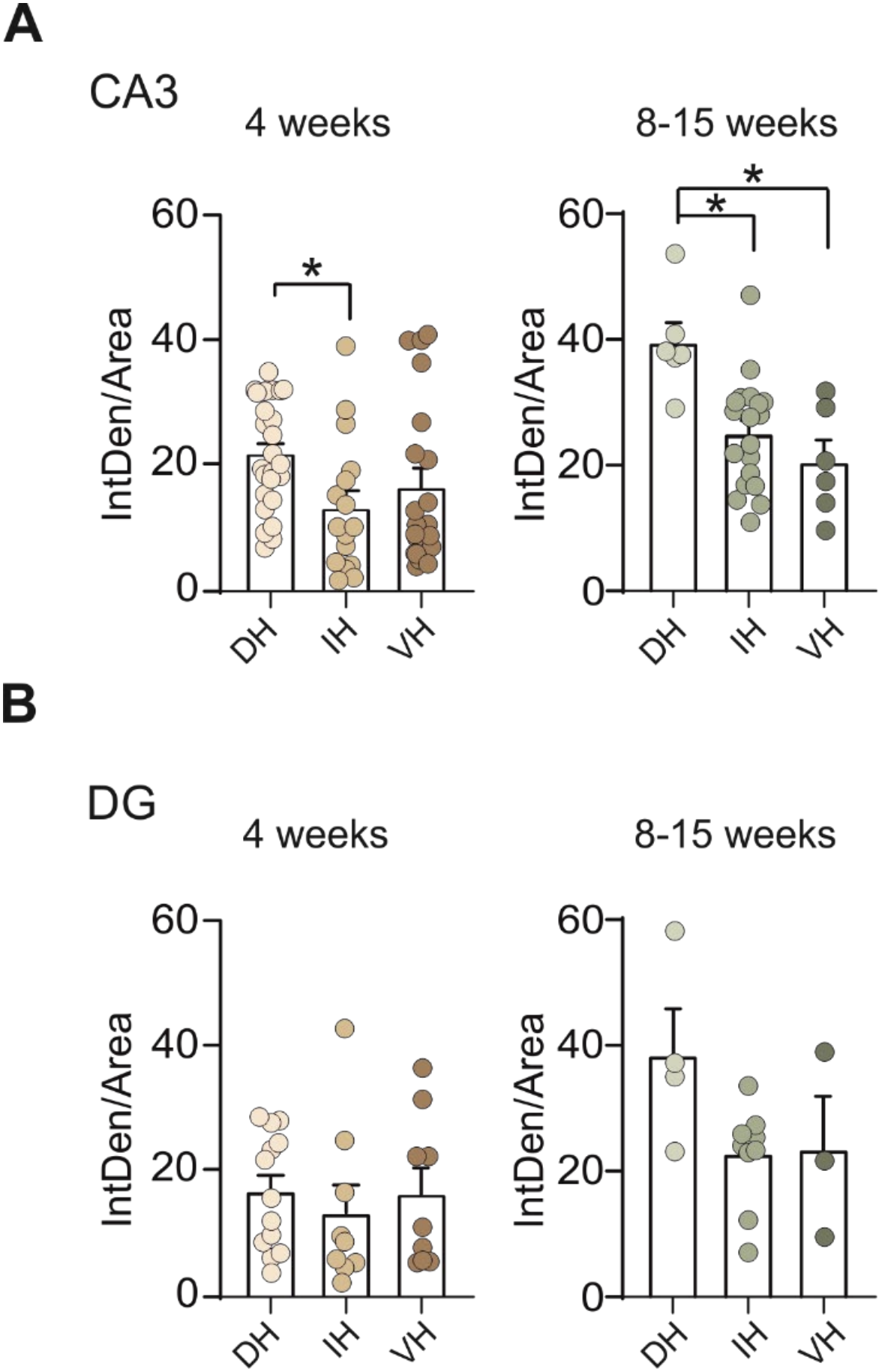
Tyrosine hydroxylase staining of catecholaminergic fibers along the longitudinal axis of the mouse hippocampus. Quantification of TH positive fiber density in DH, IH, and VH in juvenile (4 weeks old) and adult (>8-15 weeks old) mice from CA3 and DG regions. At both ages, 3-4 animals were investigated and TH staining was quantified in hippocampus of 3-24 slices per animal. **A)** Average optical density of catecholaminergic fibers in the CA3 region was significantly lower in the IH compared to DH in both juvenile and adult mice, whereas a significant difference between VH and DH was observed only in adult animals. **B)** Optical density of catecholaminergic fibers in DG region of both juvenile and adult mice was not significantly different in DH, IH and VH. Data are shown as mean ± SEM. Multiple comparisons were performed with ANOVA using post hoc Tukey’s test, * p<0.05. (Supplement for Figure 1).

**Figure S2:**
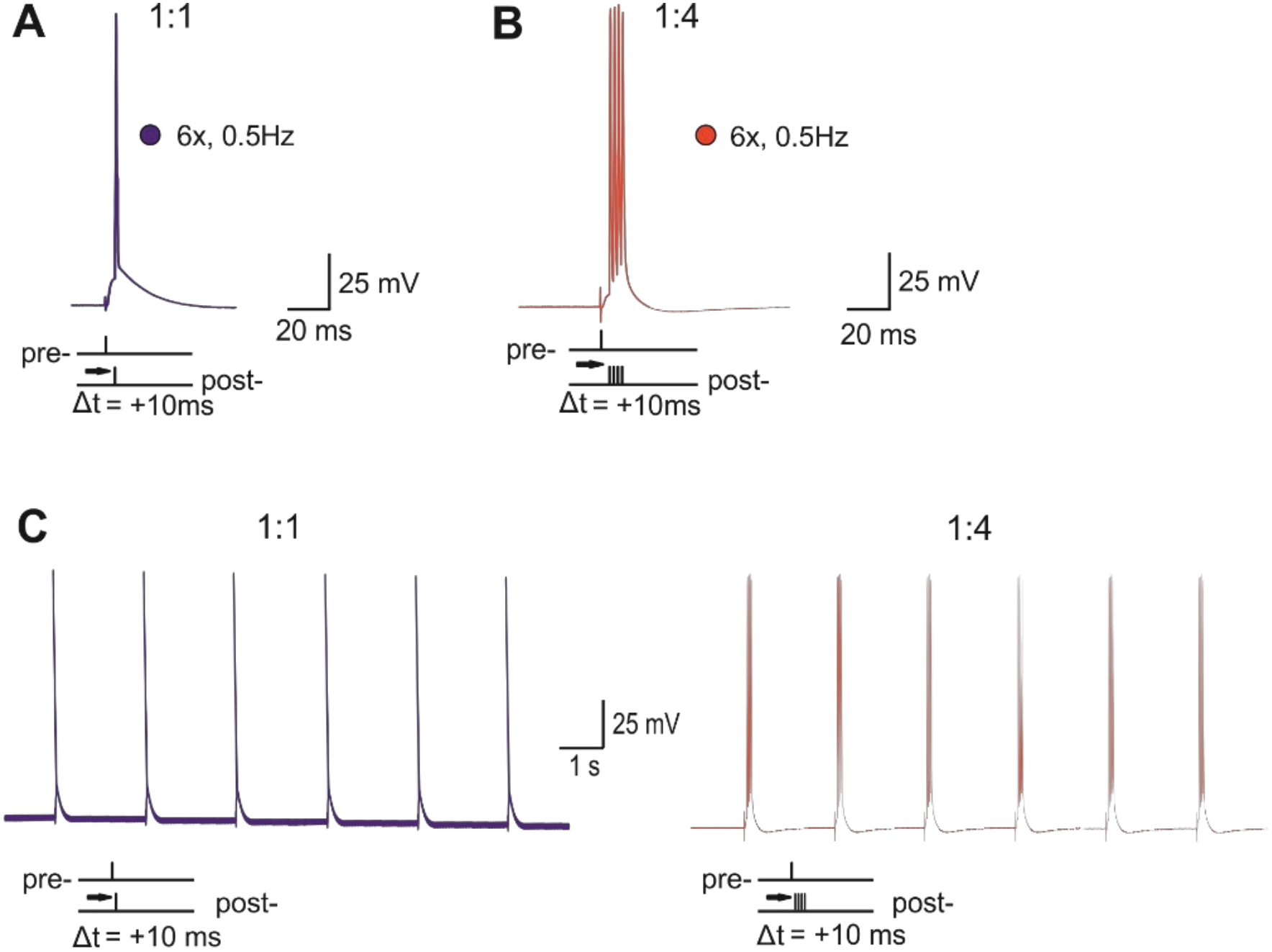
**A)** 6× 1:1 t-LTP paradigm. **B)** 6× 1:4 t-LTP paradigm. Both paradigms consisted of temporally coincident stimulation of one EPSP with either one or four postsynaptic action potentials (APs), respectively, delivered with a time delay of +10 ms. **C)** Both paradigms comprise 10 s of stimulation. (Supplement for Figures 2 and 3).

**Figure S3:**
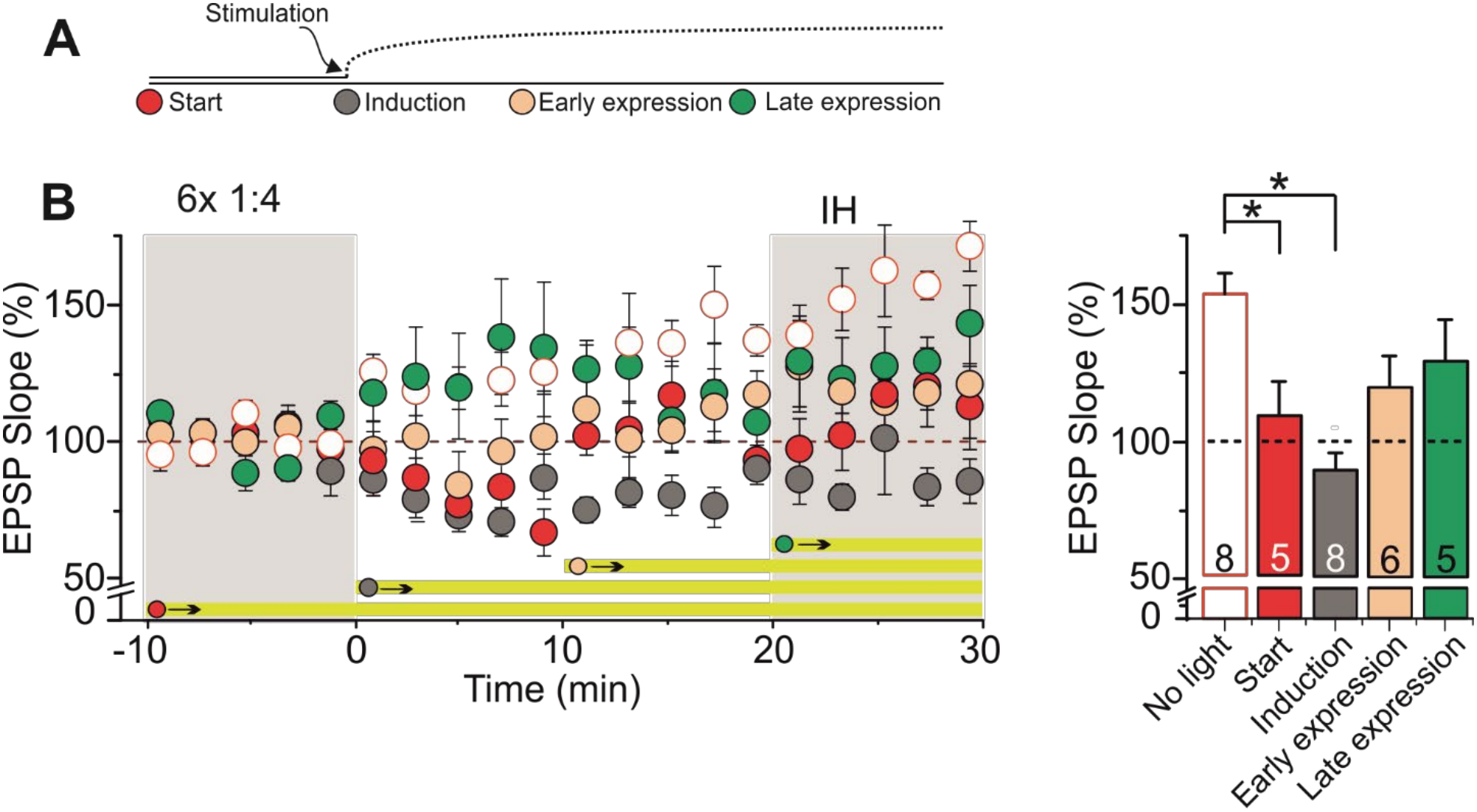
The effect of light induced inhibition of DA/NA release on 1:4 t-LTP magnitude depends on the starting point of DA/NA depletion. Patch clamp whole cell recordings were performed in acute hippocampal slices of Ai39-TH-Cre mice. Cells were recorded in CC mode at -70 mV holding potential, under illumination with white light (380-800 nm) starting at different time points during recording. Maximum DA depletion is considered to be complete 5 min after start of illumination (compare Figs. 5 and 6). Yellow shading indicates time line of illumination for each condition. **A)** Time line of illumination for the different groups: at the beginning of EPSP recording -10 min before STDP paradigm (“Start”: red symbols), with start of STDP induction (“Induction”, grey symbols), 10 min after STDP induction (“Early expression”, orange-beige symbols), and 20 min after STDP induction (“Late expression”, green symbols). **B)** The number of animals/recordings for the 6× 1:4 protocol were: Ai39-TH-Cre animals (off): n=8/N=5; “Start” group: n=5/N=3; “Induction” group: n=8/N=4; “Early expression”: n=6/N=3; “Late expression: n=5/N=2). Left: time course of t-LTP during 30 min of recording after STDP induction Right: Average magnitude of t-LTP. Data are shown as mean ± SEM. Multiple comparisons were performed with ANOVA using post hoc Tukey test, * p<0.05. (Supplement for Figure 6).

